# CNATrace uncovers hidden karyotypic confounders in cell lines

**DOI:** 10.64898/2026.12.01.770423

**Authors:** Hao Huang, Wing Hin Yip, Gabriela Stumberger, Sen Li, Katarina Gradin, Britta A. M. Bouwman, Eneritz Agirre, Karl Carlström, Jacqueline T. M. Aw, Julie Y. J. Ang, Constantin Diekmann, Marek Bartosovic, Danny Leung, Gonçalo Castelo-Branco, Piero Carninci, Nicola Crosetto, Magda Bienko, Wenjing Kang

## Abstract

Copy-number alterations (CNAs) in cell lines are a well-known but systematically overlooked source of confounding variation. DNA-based sequencing assays that broadly sample the genome, such as ChIP-seq, ATAC-seq, and Hi-C, generate reads in proportion to the number of DNA copies present, encoding a copy number (CN) profile as a by-product. Here we present **CNATrace**, a unified tool that extracts this signal from existing DNA sequencing data, enabling cost-free routine CNA quality control. We applied CNATrace to the mouse oligodendrocyte precursor cell (OPC) line, **Oli-neu**, established over 30 years ago and used in more than 76 publications, none of which includes karyotype data for this cell line. We discovered that two independently maintained Oli-neu stocks carry different karyotypes, with only one harboring high-CN amplifications across the first 40 Mb of chromosome 5, reaching eight or more copies as confirmed by DNA Fluorescence In Situ Hybridization (FISH). Interestingly, the chr5 amplification drifts bidirectionally with passage: it can expand or be lost depending on culture conditions, meaning that the same cell line can carry different CN states depending on its source and passage history. We demonstrated that these amplifications confound downstream analysis from five assay types — Hi-C, ATAC-seq, ChIP-seq, RADICL-seq, and GPSeq — in a dose-dependent manner, with higher CN producing stronger distortion. When we extended our analysis to over 6,000 public human samples from nearly 4,000 independent submitters, we found that this is a broader problem: 8 out of 35 well-sampled cell lines carried multiple CN profiles across laboratories and 7 lines carried recurrent high-CN amplifications that varied between samples. These CNAs represent critical hidden confounders in any downstream analysis performed on the affected lines. To make our findings actionable, we provide a public searchable database (https://cnatrace.ebdsweden.com) where researchers can inspect CN profiles across cell lines, submissions, and laboratories before downstream analysis.

## Introduction

Cell lines are foundational tools in biology research, yet their immortal nature makes them susceptible to karyotypic drift through the gradual acquisition of copy number alterations (CNAs) during prolonged culture. One driver of such drift is extrachromosomal DNA (ecDNA), which lacks centromeres and is unequally partitioned during mitosis, enabling rapid copy-number divergence between cell populations (Lange et al., 2022; dos Santos et al., 2023). The widely used breast cancer cell line, MCF-7, harbors substantially different copy number (CN) profiles depending on the laboratory and passage number (Ben-David et al., 2018), and mouse embryonic stem cells (mESCs) routinely acquire trisomy during standard culture (Liu et al., 1997). While CNA screening is routine for cancer cell lines, it is rarely performed when working with cells assumed to have a stable karyotype, such as non-cancerous immortalized cell lines and primary cells.

To assess CNAs, whole-genome sequencing (WGS) is currently the gold standard, but its cost makes it impractical as a routine quality-control step. Nevertheless, many DNA-based sequencing assays retain sufficient genome-wide reads that reflect CN proportionally: a locus present in eight copies generates on average four times as many reads as a diploid locus. CN profiles can therefore be extracted as secondary information from many widely used omic assays that broadly sample the genome, including ChIP-seq (Park, 2009), Hi-C (Lieberman-Aiden et al., 2009), ATAC-seq (Buenrostro et al., 2013), without performing WGS in addition. However, existing tools either detect CNAs from a single modality — e.g., CNVkit from WGS data (Talevich et al., 2016); HiNT from Hi-C data (Wang et al., 2020); epiAneufinder from single-cell ATAC-seq data (De Ruiter et al., 2023) — or they correct epigenomic signals for CN bias, for example by adjusting ChIP-seq or ATAC-seq peak intensities using a CN map derived from input DNA or matched sequencing (Ashoor et al., 2013; Su et al., 2025). However, these approaches require prior knowledge of the copy number state from an independent source. To date, there is no tool that extracts CN profiles directly from bulk ChIP-seq, ATAC-seq, Hi-C or alike data, and no unified framework spans multiple assay types for routine quality-control of cell lines broadly used for research applications.

This gap matters because hidden CNAs confound downstream analyses. Amplified loci generate inflated ChIP-seq peaks, excess ATAC-seq accessibility, and dosage-driven gene upregulation that can mimic genuine transcriptional regulation (Ashoor et al., 2013; Stranger et al., 2007; Henrichsen et al., 2009). In Hi-C, regions with high CN are sampled more frequently, inflating raw contact frequencies. Standard ICE normalization overcompensates for this effect, distorting the interaction frequency signal rather than correctly modelling the CN contribution (Servant et al., 2018). Because amplifications often involve cell proliferation-regulatory genes, the resulting confounds can be biologically plausible and difficult to detect by inspecting results alone.

We encountered this problem while studying the mouse oligodendrocyte precursor cell line, Oli-neu (RRID:CVCL_IZ82), which was immortalized with the t-neu oncogene (Jung et al., 1995). Oli-neu is cited in over 76 PubMed-indexed publications and 16 GEO Series (PubMed and GEO searches for “Oli-neu”, 27 November 2026) but has no public karyotypic data. High-CN amplifications spanning multiple regions of chromosome (chr) 5, confirmed at single-cell resolution by DNA Fluorescence In Situ Hybridization (FISH), together with amplifications on chr15, inflated ChIP-seq peaks, ATAC-seq accessibility, Hi-C contact frequencies, chromatin–RNA association detected by RNA And DNA Interacting Complexes Ligated and sequenced (RADICL-seq; Bonetti et al., 2020), differential gene expression, and distorted radial positioning measured by Genomic Loci Positioning by sequencing (GPSeq; Girelli et al., 2020). These confounds were initially attributed to genuine structure and spatial positioning of the 3D genome and differential gene expression. Of note, a second independently maintained Oli-neu stock lacks the chr5 amplification, while both stocks share an amplification on chr15. This experience motivated us to build a tool that could detect such hidden CNAs directly from existing sequencing data, without the need to perform WGS.

To address this gap, we developed CNATrace, a fast, unified tool that extracts CN profiles from any DNA-based sequencing assay that broadly samples the genome. CNATrace accepts BAM files from WGS, ChIP-seq, ATAC-seq, and other assays, or .cool/.hic files from Hi-C and operates with a single command without requiring a matched normal sample. CNATrace is designed for routine quality control (QC) of silent karyotypic drift rather than cancer subclone analysis. Beyond detection, we systematically assessed how hidden CNAs simultaneously confound five orthogonal assay types applied to the same Oli-neu cell line. We additionally applied CNATrace to 6,666 public human samples from GEO, ENCODE, and the 4D Nucleome consortium, and built a searchable database of CN profiles (https://cnatrace.ebdsweden.com). Among the 35 cell lines with sufficient data to test, 8 harbor multiple CN stocks — groups of samples from the same cell line that carry distinct large-scale CN profiles. While CNA heterogeneity among cancer cell lines with inherently unstable karyotypes is perhaps expected, systematically quantifying it across laboratories and passages has not been done before. Many of these lines, including MCF-7, HEK293, HeLa, and A549, are among the most widely used cell lines in biology; recurrent high-copy amplifications at known oncogene loci are variable between laboratories, representing uncontrolled confounders in published datasets. With this resource, researchers can look up the CN profile of a public dataset before reusing it, verify which stock of a cell line their own laboratory holds, and account for copy number in downstream analyses.

## Results

### CNATrace: a unified tool that extracts CN profiles across DNA-based assays

CNATrace divides the genome into fixed-width bins (default: 50 kb), counts reads per bin, and corrects for GC-content bias and mappability. Because regions of different GC content can be sequenced at different efficiency, creating systematic read-depth variation unrelated to copy number, CNATrace applies GC correction when it detects significant GC bias and automatically skips it otherwise. CNATrace normalizes the corrected counts to the genome-wide median, segments the resulting log₂ ratio profile by circular binary segmentation (CBS; Olshen et al., 2004) to identify contiguous regions of consistent CN, and assigns integer CN states to each segment. The output is a genome-wide CN profile with an interactive HTML report that includes quality metrics (Figure 1A). As an example, we ran CNATrace on WGS data from Oli-neu (Bienko-Crosetto Lab stock CD16, see Supplementary Table 1) and obtained a profile showing clear amplifications on chr5 (log₂ ratio ≈ 3, on average: 8-fold gain) and chr15 (log₂ ratio ≈ 2, on average: 4-fold gain), with the remainder of the genome near diploid (Figure 1B).

**Figure 1.**
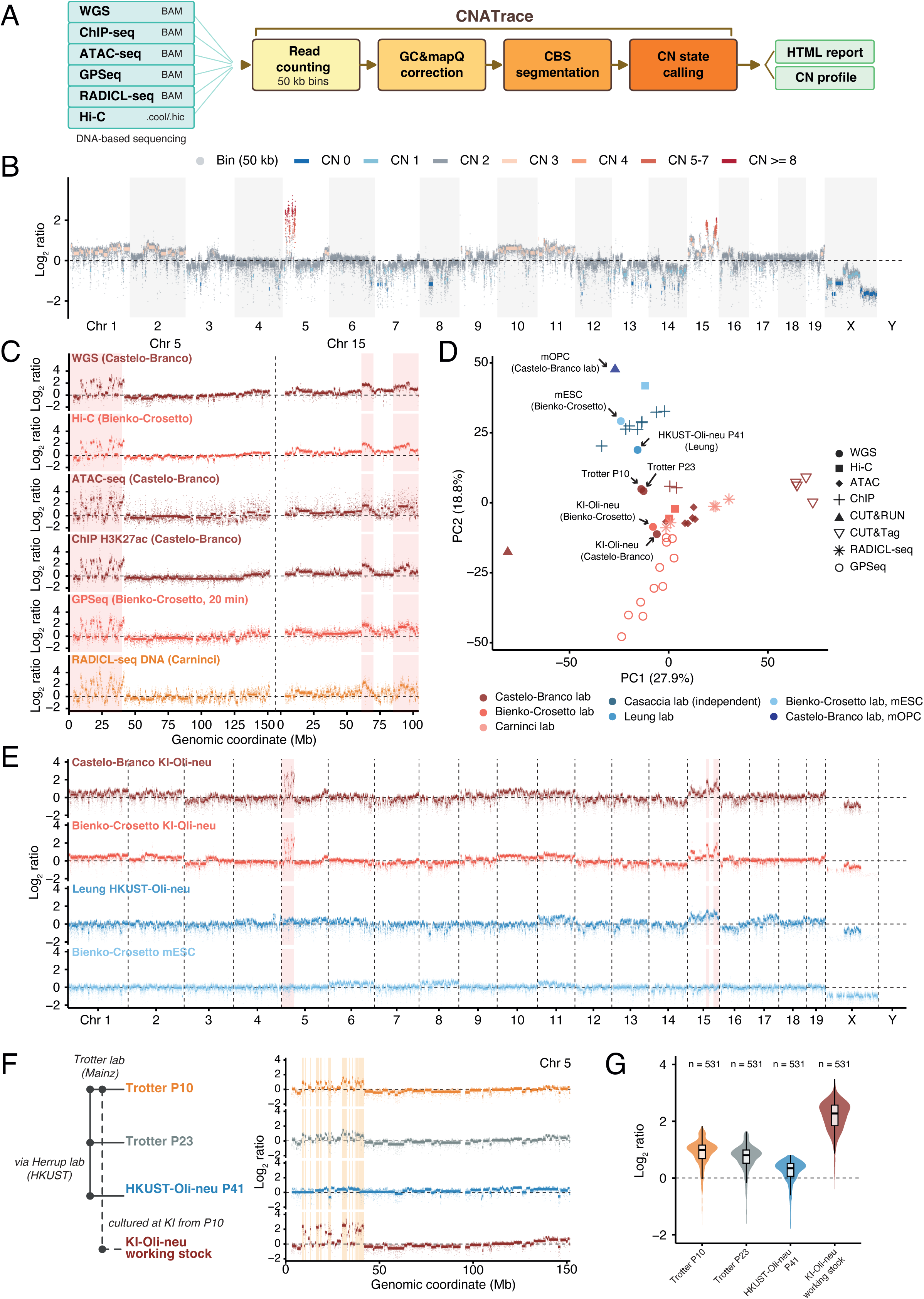
CNATrace reveals CN profiles across DNA-based assay types and uncovers divergent Oli-neu karyotypes. (A) Schematic of the CNATrace workflow. BAM files from WGS, ChIP-seq, ATAC-seq, GPSeq, and RADICL-seq, or .cool/.hic files from Hi-C, are processed through fixed-width genomic binning, GC and mappability correction, and CBS to produce a genome-wide CN profile with an interactive HTML report. **(B)** Genome-wide CN profile from WGS of KI-Oli-neu (Bienko-Crosetto lab) at 25 kb bin resolution. Dots, bin-level log₂ ratios; horizontal lines, CBS segments. **(C)** CN profiles for chr5 and chr15 at 25 kb bin resolution from six assay types applied to KI-Oli-neu cells. Dots, bin-level log₂ ratios; horizontal lines, CBS segments. Red-shaded zones, amplification loci on chr5 (0–40 Mb) and chr15 (61–70 Mb, 85–104 Mb). **(D)** PCA of genome-wide CN profiles from 47 DNA-based samples, binned at 1 Mb resolution across 20 chromosomes. Samples span eight assay types — WGS (n = 6), Hi-C (n = 3), ATAC-seq (n = 6), ChIP-seq (n = 10), CUT&RUN (n = 2), CUT&Tag (n = 4), RADICL-seq (n = 5) and GPSeq (n = 11) — from five laboratory sources. Marker shape, assay type; colour, laboratory source. Note: of the two CUT&RUN samples (GSE163495), one is Oli-neu (grouping with amplified samples) and one is from primary mouse OPCs (grouping with diploid samples). CUT&Tag and CUT&RUN samples are outliers due to sparse genome-wide coverage. **(E)** Genome-wide CN profiles for four WGS samples at 25 kb bin resolution. From top to bottom: KI-Oli-neu (Castelo-Branco lab), KI-Oli-neu (Bienko-Crosetto lab), HKUST-Oli-neu (Leung lab) and mESC (Bienko-Crosetto lab; diploid reference). **(F)** Chr5 CN profiles at 25 kb bin resolution from four Oli-neu stocks (WGS). Left panel: lineage tree showing the passage history from J. Trotter’s laboratory (Johannes Gutenberg University Mainz). Amber-shaded bands, 14 differentially amplified regions. **(G)** Violin plots of bin-level log₂ ratios within the 14 differentially amplified regions across the four stocks (n = 531 bins each). Boxes show the median and interquartile range; dashed line, diploid level (log₂ ratio = 0).

We then tested whether the CN profile could be recovered from other sequencing assays by analyzing data from six assay types applied to the same Oli-neu stock: WGS, Hi-C, ATAC-seq, ChIP-seq (H3K27ac), GPSeq, and RADICL-seq (Figure 1C). All six modalities detected the same chr5 and chr15 amplifications concordantly, regardless of the read depth or target of each assay. We note, however, that Cleavage Under Targets and Release Using Nuclease (CUT&RUN) and Cleavage Under Targets and Tagmentation (CUT&Tag) data do not provide sufficient genome-wide coverage for reliable CN profiling because of high signal enrichment over the targeted genomic regions and sparsity of off-target reads. Accordingly, CUT&RUN and CUT&Tag samples appear as outliers in the Principal Component Analysis (PCA) shown in Figure 1D (CN profiles in Supplementary Figure 1).

### Oli-neu karyotypes diverge across laboratories and passages

Having established that CNATrace consistently detects the chr5 and chr15 amplifications across multiple assays, we asked whether all Oli-neu stocks carry the same alterations. PCA on CN profiles from 47 samples spanning 8 assay types and 5 laboratory sources revealed that samples cluster by CN state rather than by assay or laboratory (Figure 1D, Supplementary Figure 2). We compared WGS profiles from 4 samples and found that two independently maintained Oli-neu stocks carry fundamentally different CN profiles (Figure 1E). The KI-Oli-neu working stock (Castelo-Branco laboratory, Karolinska Institutet) and the Bienko-Crosetto lab stock (derived from KI-Oli-neu) both carry high-CN amplifications across the first ∼40 megabases (Mb) of chr5 (peaks at log₂ ≈ 3, ≥ 8 copies), together with broad gains across chr15 reaching log₂ ≈ 2 at the distal end. In contrast, the HKUST-Oli-neu stock (Leung laboratory) shares the chr15 gains but is near diploid on chr5. This demonstrates that the chr5 amplification is stock-specific, with the same cell line being propagated with different karyotypes at different laboratories.

We also found that the chr5 amplification is not static but drifts bidirectionally across passages. All Oli-neu stocks in this study originate from J. Trotter’s laboratory (Johannes Gutenberg University Mainz). We compared CN profiles across passages from two independent lineages (Figure 1F–G). Among the original Trotter aliquots held at KI, the chr5 amplification decreases from P10 (Trotter passage 10) to P23 (Trotter passage 23), which retains only a low-level residual amplification on chr5. The HKUST-Oli-neu stock, obtained at late passage (P41) via K. Herrup’s laboratory, is near diploid on chr5, consistent with continued loss at higher passage. Unexpectedly, the KI-Oli-neu working stock — derived from the same P10 aliquot but further cultured at KI — carries the highest chr5 amplification (log₂ ≈ 3, ≥ 8 copies), indicating that the amplification can also expand during culture. This bidirectional drift is consistent with ecDNA dynamics, in which extrachromosomal elements can be gained or lost through unequal segregation during mitosis depending on selective pressure (see Discussion). The chr15 amplification, in contrast, remained stable across all stocks and passages tested (Supplementary Figure 3), consistent with chromosomal integration. This asymmetry means that experiments performed at different passages may carry different CN states on some chromosomes but not others, adding an invisible confounder to cross-study comparisons. Taken together, these results show that the same cell line can harbor fundamentally different karyotypes across laboratories and passages. Amplified samples (chr5 and chr15) formed one PCA cluster, whereas near-diploid mESC, HKUST-Oli-neu, and late-passage KI-Oli-neu clustered together (Figure 1D, Supplementary Figure 2). Notably, even the CUT&RUN and CUT&Tag samples, whose individual CN profiles are too noisy for reliable segment-level calling (Supplementary Figure 1), clustered correctly, with the Oli-neu CUT&RUN grouping with amplified samples and the primary mOPC CUT&RUN grouping with diploid samples (Supplementary Figure 2). This confirms that CNATrace is able to distinguish the two Oli-neu stocks regardless of the assay used.

### DNA FISH confirms the chr5 amplification at single-cell resolution

To validate the amplifications detected by CNATrace independently of sequencing, we performed DNA iFISH (Gelali et al., 2019) on Oli-neu and mESC cells, using five probes targeting 25 kb regions on chr5 (Figure 2A). We designed four probes (Probe 1, Probe 2, Probe 4, Probe 5) targeting amplified regions and one probe (Probe 3) as a diploid control (Supplementary Table 2). We overlaid the FISH-derived CN estimates on the WGS CN profile and found that they agreed quantitatively at each probe position (Figure 2A–D). In Oli-neu cells in G1 phase, the amplification manifested as multiple (>4) fluorescent dots per nucleus, whereas the control probe yielded on average two dots per nucleus, as expected for a diploid locus (Figure 2B). We also applied the same probes to mESC and observed on average two dots per nucleus for all five probes (Supplementary Figure 4). To quantify the agreement between FISH and sequencing, we plotted the FISH fold-change against the WGS fold-change (both normalized to the diploid control Probe 3) and found perfect rank concordance across all five probes (Spearman ρ = 1.00, exact permutation p = 0.017, two-sided), with points lying near the identity line (Figure 2C). We further confirmed that the amplification is cell-line-specific and consistent across individual nuclei by paired comparison of dot counts per nucleus between Oli-neu and mESC (Figure 2D). DNA FISH thus provides independent, single-cell confirmation that CN detection by CNATrace is quantitatively accurate.

**Figure 2.**
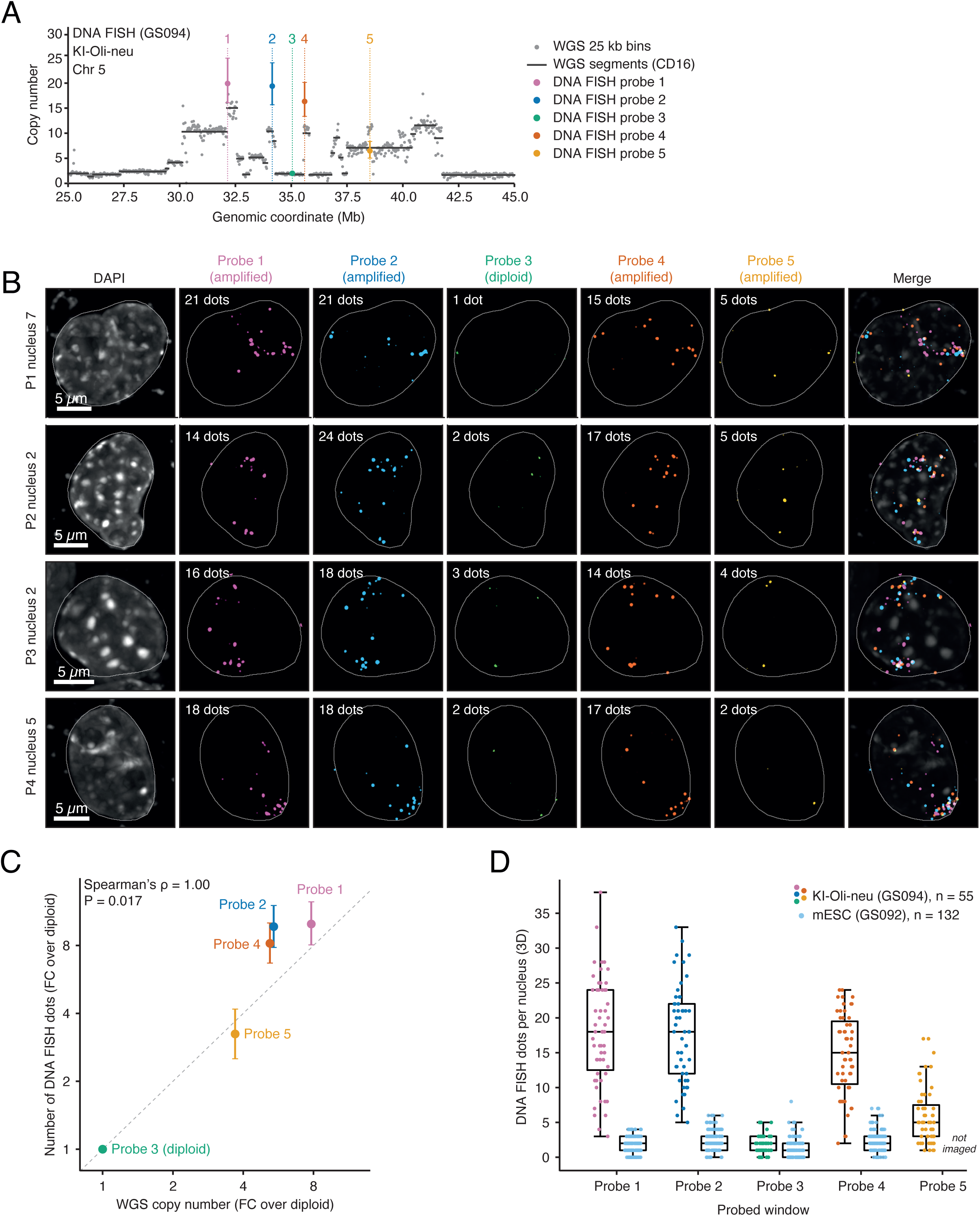
DNA-FISH confirms the chr5 amplification at single-cell resolution. (A) Copy number along chr5 (25–45 Mb, mm10) in KI-Oli-neu cells (Bienko-Crosetto lab). Grey points, WGS read depth in 25 kb bins; black lines, CNATrace segments; copy number = 2 × 2^(log₂ ratio). Dotted lines mark the five 25 kb DNA-FISH probe regions (Probe 1, Probe 2, Probe 3, Probe 4 and Probe 5). Coloured points are DNA-FISH CN estimates: 2 × (mean dots per nucleus at the probe / mean dots per nucleus at the diploid control Probe 3). Error bars, 95% bootstrap confidence intervals. **(B)** Four representative G1 nuclei, one from each of four fields. The number in each panel is the number of dots for that nucleus. The outline is the nucleus segmentation. The p represents the field of view. Images are maximum-intensity projections of deconvolved z-stacks; probe signal is shown only within the displayed nucleus. **(C)** Fold change over Probe 3 measured by DNA-FISH versus WGS, on log–log axes. Dashed line, identity; error bars, 95% bootstrap confidence intervals. Spearman ρ = 1.00, exact permutation p = 0.017 (two-sided, n = 5 probes). **(D)** Dots per G1 nucleus for each probe in KI-Oli-neu and mESC. Each point is one nucleus; boxes show the median and interquartile range, whiskers extend to 1.5 × IQR. Probe 5 was not imaged in mESC. Oli-neu n = 55, mESC n = 132, each from 5 fields of view.

### Copy-number amplifications confound five orthogonal assay types

Having verified the chr5 amplification, we asked how it affects downstream analyses. We examined five assays (Hi-C, CAGE, ATAC-seq, RADICL-seq, and GPSeq) alongside the WGS CN profile in an aligned multi-panel view of the chr5 amplified zone (Figure 3A–B). Each assay showed a distinct but characteristic distortion at the amplified locus. The Hi-C map shows elevated contact frequency across the amplified zone; the contact pattern resembles genuine chromatin structure but is confounded by CN, as the multiple copies of this region — which form cloud-like dot clusters visible in DNA FISH images (Figure 2B) — inflate the contact signal. The CAGE track shows an excess of highly upregulated genes, with inflated fold-changes and statistical significance, driven by dosage rather than transcriptional regulation. The ATAC-seq track shows inflated peak significance, with more copies producing more reads, thus yielding artificially strong peaks. The RADICL-seq track shows dramatically elevated RNA–chromatin contact diversity, because multiple copies of the same locus are distributed across the nucleus and each can contact different RNA species, inflating the apparent interaction repertoire. Lastly, the GPSeq scores in the amplified region show abrupt fluctuations relative to adjacent diploid bins — changes too large to reflect genuine radial repositioning — and converge toward intermediate values because population-level averaging across many copies at diverse nuclear positions collapses the signal toward the midpoint between the nuclear interior and periphery. As a control, we applied the same six-panel view to a diploid region of chr5 (55–105 Mb) and observed baseline signals across all assays (Figure 3C). We found the same pattern on chr15 at correspondingly reduced magnitude (Figure 3D), confirming that confounding scales with copy number.

**Figure 3.**
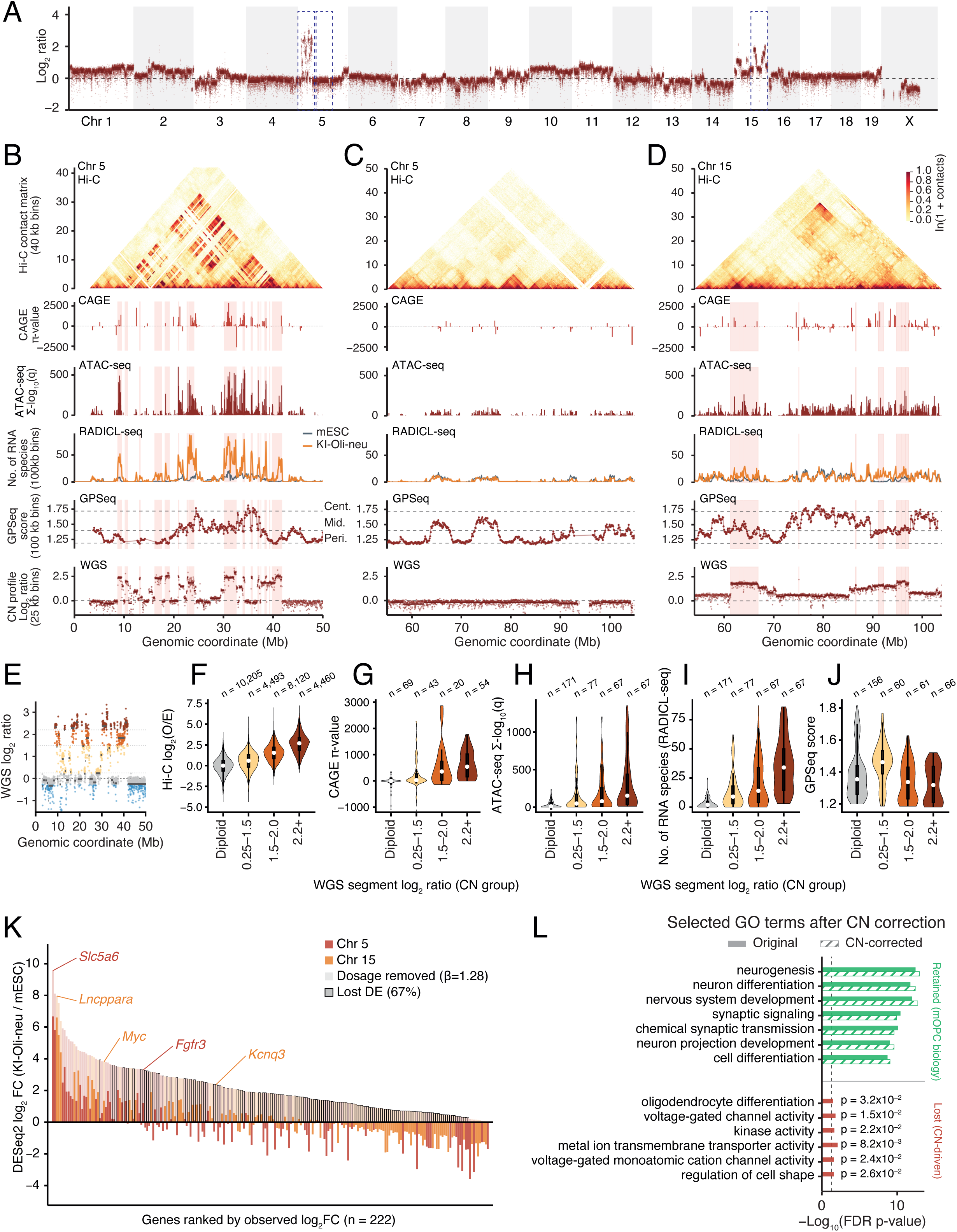
Copy-number amplifications confound five orthogonal assay types. (A) Genome-wide CN profile from WGS of KI-Oli-neu (Bienko-Crosetto lab). Dashed boxes indicate the regions shown in panels B, C and D. **(B)** Six-panel multi-assay view of chr5 (0–50 Mb), with shared x-axis. Light pink vertical bands mark WGS bins with log₂ ratio ≥ 2.0. From top to bottom: Hi-C contact map (rotated triangle, mean of two replicates, 40 kb bins, ln(1 + counts)-transformed); CAGE π-values (log₂FC × −log₁₀(padj), DESeq2, Oli-neu / mESC, n = 3 replicates); ATAC-seq peak significance (−log₁₀ q-value, MACS2 broadPeak); RADICL-seq distinct RNA species per 100 kb bin (FDR < 0.05); GPSeq radial positioning score (mean of two replicates, 100 kb bins); WGS CN profile (25 kb bins). **(C)** Same six-panel view for a diploid region of chr5 (55–105 Mb), with identical y-axis scales. **(D)** Same six-panel view for chr15 (54–104 Mb), with identical y-axis scales. **(E)** WGS bin-level log₂ ratios along chr5 (0–50 Mb), coloured by CN group: diploid control (grey, log₂ −0.25 to 0.25), and three amplified groups (yellow-to-brown gradient: 0.25–1.5, 1.5– 2.2, >2.2). Blue, diploid control region (chr5: 42–50 Mb). Dashed lines mark the group boundaries. **(F–J)** Violin plots of assay signals for chr5 bins grouped by local WGS CN as in (E). Boxes show the median and interquartile range; white dot, median. From left to right: (F) Hi-C log₂(observed/expected), n = bin pairs; (G) CAGE π-value, n = genes; (H) ATAC-seq summed peak significance, n = 100 kb bins; (I) RADICL-seq distinct RNA species, n = 100 kb bins; (J) GPSeq score, n = 100 kb bins. **(K)** Waterfall plot of 222 upregulated genes in amplified bins (log₂ ratio > 1.0 on chr5 or chr15), ranked by CAGE differential expression log₂FC (DESeq2, Oli-neu vs mESC). Full bar height, observed log₂FC before correction; solid portion, CN-corrected residual. Black borders, genes that lost DE status after correction. **(L)** Selected GO terms before (solid bars) and after (hatched bars) CN correction, showing −log₁₀(FDR p-value). Top group: retained terms (true OPC biology). Bottom group: lost terms (CN-driven). Dashed line, FDR = 0.05.

To quantify the dose–response relationship, we classified chr5 bins into four CN groups based on the WGS log₂ ratio and plotted assay signals for each group (see Methods). All five assays showed monotonic dose-dependent responses (Figure 3E–J): CAGE, RADICL-seq, and ATAC-seq signals increased with CN; GPSeq scores converged to intermediate radial positions with narrowing variance; Hi-C contact frequency increased with CN. This demonstrates that confounding scales continuously with local copy number.

We then asked what fraction of differential gene expression at amplified loci reflects genuine transcriptional regulation versus CN-dependent dosage effects. We regressed the CAGE log₂ fold-change (Oli-neu vs mESC) against the CN log₂ ratio for genes in amplified bins and used the resulting slope to estimate the dosage contribution for each gene (see Methods). Of the significantly upregulated genes in amplified regions, approximately two-thirds lost their status as differentially expressed genes (DEGs) after subtracting the dosage component (Figure 3K). Some genes — such as *Fgfr3*, a genuine OPC marker — retained significant expression after correction, confirming real transcriptional upregulation beyond dosage. Other genes — such as *Kcnq3*, a voltage-gated potassium channel — were entirely explained by CN.

We further performed Gene Ontology (GO) enrichment analysis on the original and CN-corrected gene lists (Figure 3L and Supplementary Figure 5). Core neurodevelopmental terms, such as “neurogenesis”, “nervous system development”, “synaptic signalling”, “cell differentiation”, were retained after correction, confirming genuine OPC biology. In contrast, several terms were lost, including “voltage-gated channel activity”, “kinase activity”, and “regulation of cell shape”, along with “oligodendrocyte differentiation”. Oli-neu was cultured in proliferative conditions, which is consistent with the loss of the latter biological term after correction. These terms depended on dosage-confounded genes whose apparent upregulation was driven by copy number rather than transcriptional identity. Taken together, these results reveal that hidden CNAs systematically distort the downstream biological signals across every assay tested and can lead to misguiding conclusions if CN-based correction is not applied.

### A public database of CNA heterogeneity across human cell lines

Given our discovery in Oli-neu, we asked how common it is for the same cell line to possess distinct karyotypes across publicly available data. We applied CNATrace to 6,666 human samples deposited by 3,749 independent submitters: 6,187 control ChIP-seq samples (4,675 from 3,717 GEO studies and 1,512 from 16 ENCODE laboratories) together with 479 Hi-C samples from 18 laboratories of the 4D Nucleome consortium. Among 35 cell lines with sufficient data (at least 20 samples without a quality warning and not duplicate deposits, from at least three independent laboratories), we found that 8 harbored multiple CN stocks — groups of samples from the same cell line carrying distinct large-scale CN profiles: MCF-7, HEK293, HeLa, A549, U2OS, HepG2, LNCaP, and MDA-MB-231 (Figure 4A and Supplementary Table 3). These are predominantly cancer cell lines with inherently complex and unstable karyotypes. CNAs are therefore expected in these lines, but the extent and systematic nature of the divergence between laboratories had not been previously quantified.

**Figure 4.**
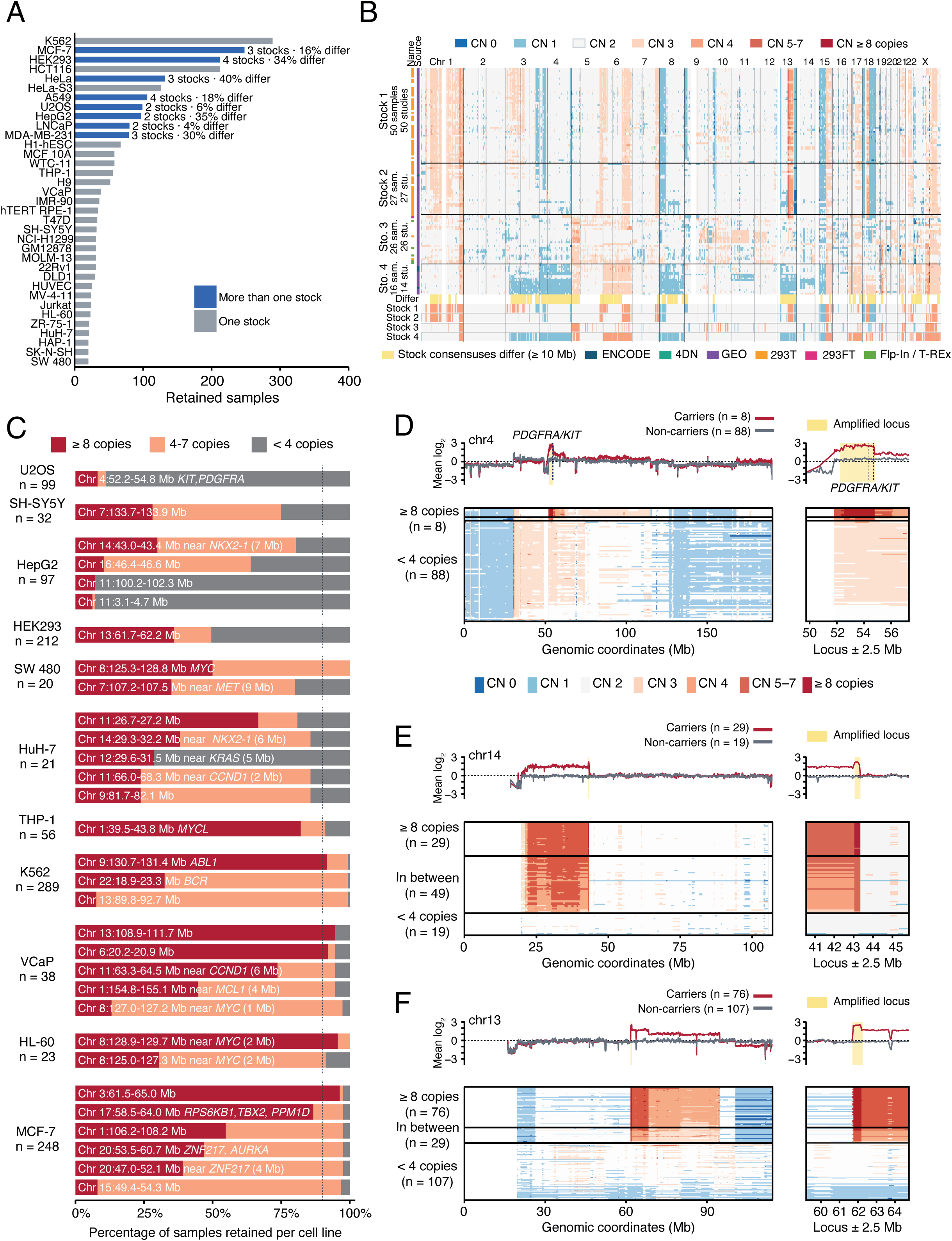
CNA heterogeneity across human cell lines and a public database. (A) Bar plot of the 35 cell lines with at least 20 retained samples from at least 3 independent laboratories, ranked by sample count. Blue, more than one CN stock, annotated with the number of stocks and the share of the autosomes on which the two most different stocks disagree; grey, single stock. **(B)** Genome-wide CN heatmap for HEK293: 119 of 212 retained samples assigned to four CN stocks (93 unassigned samples not shown). Each row, one sample; columns, 500 kb bins. Strips at the left: the derivative name the sample’s own record uses (293T, 293FT, Flp-In/T-REx; blank when none) and the source database. Below the heatmap: yellow, the 42 contiguous regions ≥ 10 Mb (1,054 Mb in all) where at least two stock consensuses differ; then each stock’s consensus per bin (blue, loss; white, neutral; orange, gain). **(C)** Every recurrent high-copy amplification (31 loci in 11 cell lines), one bar per locus grouped by line, labelled with the locus and the oncogene it contains or lies near. Bar segments, share of the line’s retained samples at ≥ 8 copies (dark red), 4–7 copies (orange) or < 4 copies (grey) at the locus, scored from each sample’s mean log₂ ratio over the locus. Lines are ordered by the share of their most shared locus; dashed line, the 90% at which an amplification counts as fixed in the line. **(D)** Example locus: U2OS chr4:52.2–54.8 Mb (KIT, PDGFRA), at ≥ 8 copies in 8 of 99 retained samples from 8 laboratories. Top: mean log₂ ratio per 50 kb bin along chr4 for carriers (red, n = 8) and non-carrier samples (grey, n = 88); yellow, the locus; dashed lines, positions of KIT and PDGFRA. Bottom: per-sample heatmap of called segments along chr4 in the colours of (B), carriers first, then samples in between (4–7 copies, n = 3), then non-carriers. Right: the same two panels for the locus ± 2.5 Mb. **(E)** Example locus: HepG2 chr14:43.0–43.4 Mb (carriers n = 29, in between n = 49, free n = 19), presented as in (D). **(F)** Example locus: HEK293 chr13:61.7–62.2 Mb (carriers n = 76, in between n = 29, free n = 107), presented as in (D).

To illustrate the scale of divergence, we examined HEK293 in detail (Figure 4B). We identified four distinct CN stocks from independent studies, with consensus profiles differing in 42 regions of 10 Mb or more (1,054 Mb in total). The derivative names in the sample records do not resolve these stocks: samples labelled as “HEK293T” make up most of two different stocks (39 of 50 in stock 1 and 25 of 27 in stock 2), so the same derivative name circulates with two different genomes, while the Flp-In/T-REx records fall in stock 3, and stock 4 carries no derivative name at all. We observed similar multi-stock patterns in the remaining seven cell lines (Supplementary Figures 6–9, https://cnatrace.ebdsweden.com).

Beyond whole-genome stock divergence, we identified 31 recurrent high-copy amplifications (≥ 8 copies, 0.2–7.2 Mb in size) in at least 5 samples from at least 2 independent laboratories, across 11 cell lines (Figure 4C). These included amplifications containing well-known oncogenes such as ABL1 and BCR in K562 cells, MYC in SW 480 cells, KIT/PDGFRA in U2OS cells, RPS6KB1/TBX2/PPM1D and ZNF217 in MCF-7 cells, and MYCL in THP-1 cells. Many of these amplifications were variable between laboratories, creating an invisible and uncontrolled confounder across studies. We highlight three examples: (1) in U2OS, a high-copy amplification at the KIT/PDGFRA locus on chr4 was present in a minority of samples while the majority were diploid (Figure 4D); (2) in HepG2, approximately 30% of samples carried an amplification on chr14 near the NKX2-1 gene (Figure 4E); and (3) in HEK293, more than a third of samples carried an amplification on chr13 (Figure 4F). Per-line amplification detail is available in Supplementary Figures 10–12 and at https://cnatrace.ebdsweden.com.

To make these findings actionable, we built a public searchable database (https://cnatrace.ebdsweden.com) where researchers can look up any analyzed cell line and inspect its CN profile across submissions and laboratories, verify which stock their laboratory holds, and account for copy number in downstream analyses. The database currently hosts all samples analyzed in this study. CNA heterogeneity is not a rare edge case: it affects widely used cell lines across laboratories and our database provides a practical starting point for addressing it.

## Discussion

We have developed CNATrace, a unified tool for routine copy-number quality control that accepts BAM files from any DNA-based sequencing assay and .cool/.hic files from Hi-C. Using the Oli-neu mouse oligodendrocyte precursor cell line as a case study, we demonstrated that CN profiles are a robust signal preserved across six assay types and multiple laboratories — a fingerprint that can be extracted cost-free from existing data without the need for additional WGS. We verified the amplified regions by DNA FISH, providing single-cell confirmation of the bulk CN profiles called by CNATrace.

Our finding that two independently maintained Oli-neu stocks carry divergent CN profiles under the same name highlights a broader problem. When we profiled 6,666 public human samples and focused on the 35 cell lines with sufficient data for stock analysis, 8 harbored multiple CN stocks (defined by large-scale karyotypic divergence) and 7 lines without stock divergence carried recurrent focal amplifications that varied between samples, so that 15 out of 35 lines were heterogeneous in some way. These are lower bounds: a minority stock is detectable only in lines with about 50 or more samples (Supplementary Table 4), which 24 of the 35 lines do not reach. Moreover, the 8 multi-stock lines are part of the set of 11 lines sampled deeply. This problem is not limited to poorly characterised lines: all eight multi-stock lines have reference STR profiles and have been repeatedly authenticated, yet STR confirms cell line identity, not karyotypic stability, i.e., two stocks of the same line can pass authentication despite carrying different CN profiles. These findings underscore that researchers cannot assume a cell line carries the expected karyotype simply because it bears a familiar name and routine CN profiling by low-pass WGS or other cost-effective karyotyping approaches should be performed every time a new cell line is introduced in a laboratory before it gets used for genomic profiling by more specialized methods.

Beyond laboratory-to-laboratory divergence, we found that the chr5 amplification in Oli-neu drifts bidirectionally with passage: among the original Trotter aliquots and the late-passage HKUST stock, the amplification is progressively lost, yet the KI working stock — derived from the same P10 aliquot — carries the highest amplification, indicating that it can also expand during culture. This raises the question of the underlying mechanism. Notably, Oli-neu is not a clonal cell line (J. Trotter, personal communication), meaning the population consists of independently immortalized cells that may have acquired different CNAs over time. Different aliquots distributed to laboratories could therefore have contained different subpopulation compositions from the start. Beyond initial composition, the amplification also changes with passage. Our DNA FISH data show that, in the KI working stock, essentially all cells in G1 carry the amplification consistently across individual nuclei (Figure 2B, D). We consider the most parsimonious explanation to be ecDNA, i.e., amplified sequences carried on acentric elements that lack centromeres, which are randomly segregated during mitosis (Turner et al., 2017; Verhaak et al., 2019). Under this model, ecDNA copies can be lost in the absence of selective pressure — explaining the decay from P10 to P23 and the near-diploid state of HKUST P41 — or amplified when selective pressure favours cells carrying more copies, potentially explaining the expansion in the KI working stock. We cannot, however, rule out a contribution from clonal competition, in which cells that gain or lose the amplification have different fitness depending on culture conditions. Three experiments could distinguish between these mechanisms: DNA FISH performed at multiple passages would reveal whether CN decreases uniformly across all cells (consistent with ecDNA loss) or whether a bimodal distribution emerges (consistent with clonal competition). Examining mitotic cells by DNA FISH would test the ecDNA hypothesis directly, as extrachromosomal elements are excluded from the mitotic spindle and appear as fluorescent dots outside the condensed chromosomes during metaphase. Single-cell CNA profiling approaches such as scCUTseq (Zhang et al., 2024) or ACT (Minussi et al., 2021) applied across multiple passages could further resolve the population-level dynamics of amplification loss. In contrast, the chr15 amplification remained stable across all passages we tested (Supplementary Figure 3), consistent with a chromosomal rearrangement faithfully segregated during mitosis. The coexistence of unstable (chr5) and stable (chr15) amplifications in the same cell line underscores that different CNAs within a single genome can have fundamentally different dynamics and origins.

The CNA-driven confounding of downstream analyses is not binary but dose-dependent: high-CN regions affect downstream signals the most, and the distortion scales continuously with local copy number across all five assays tested. This makes the 31 recurrent focal amplifications we identified across 11 human cell lines particularly problematic. Most of these amplifications, including those encompassing KIT/PDGFRA in U2OS, BCR in K562 and ZNF217 in MCF-7, are carried by some stocks of the corresponding cell line but absent, or present at lower copy number, in others. This means that studies drawing on different deposits of the same line may face different confounding landscapes without knowing it. Therefore, any experiment that compares conditions using an affected cell line (e.g., differential ChIP-seq peaks; differential gene expression; Hi-C contact frequencies; RADICL-seq chromatin–RNA associations; GPSeq radial positioning) risks attributing dosage-driven signal differences to the biological variable under study. In the Oli-neu case, CN correction caused the loss of “oligodendrocyte differentiation” as a significant GO term — a key pathway for this cell line’s identity — illustrating how deeply CNA confounding can affect biological interpretation.

In conclusion, CNATrace enables cost-free, routine copy-number quality control from any DNA-based sequencing data that broadly samples the genome, requiring only a single command and no matched normal sample. We recommend running CNATrace on existing DNA sequencing data as a routine QC step to identify and account for hidden CNAs before downstream analysis. The accompanying public database (https://cnatrace.ebdsweden.com) serves as a community resource for CN-aware experimental design and data reuse.

## Methods

### Experimental Methods Cell lines and culture

We cultured mouse embryonic stem cells (mESC) on vessels coated with 0.1% gelatin (Millipore, cat. no. SF008) in complete medium consisting of Knockout DMEM (Thermo Fisher Scientific, cat. no. 10829018), 1× GlutaMAX Supplement (Thermo Fisher Scientific, cat. no. 35050061), 1× MEM Non-Essential Amino Acids (Thermo Fisher Scientific, cat. no. 11140050), 15% FBS (Thermo Fisher Scientific, cat. no. 16141079), 0.1 mM β-mercaptoethanol (Thermo Fisher Scientific, cat. no. 21985023), 1000 unit/ml leukemia inhibitory factor (LIF; Millipore, cat. no. ESG1107), 1 µM MEK inhibitor PD0325901 (Sigma-Aldrich, cat. no. 444966) and 3 µM GSK3 inhibitor CHIR99021 (Sigma-Aldrich, cat. no. 361559). This mESC line was a generous gift from Prof. Simon Elsässer at Karolinska Institutet.

We cultured the oligodendrocyte precursor cell line Oli-neu (KI-Oli-neu stock) on vessels coated with 0.01% poly-L-lysine solution (Sigma-Aldrich, cat. no. P4707) in serum-free culture medium containing DMEM (Thermo Fisher Scientific, cat. no. 41965062), 0.1% FBS (Sigma-Aldrich, cat. no. F9665), 1× N-2 supplement (Thermo Fisher Scientific, cat. no. 17502048), 340 ng/ml T3 (Sigma-Aldrich, cat. no. T6397), 400 ng/ml T4 (Sigma-Aldrich, cat. no. T1775), 10 ng/ml bFGF (Sigma-Aldrich, cat. no. SRP3043) and 1 ng/ml PDGF-BB (Sigma-Aldrich, cat. no. SRP3138). The HKUST-Oli-neu stock (Leung laboratory) was cultured in DMEM/F12 medium supplemented with 1% fetal horse serum, 1% N2 supplement and 1% penicillin/streptomycin on plates coated with 0.01% poly-L-lysine overnight (Sigma-Aldrich, cat. no. A-005-M), following the original conditions described by Jung et al. (1995). The two stocks were thus maintained under different culture conditions: KI-Oli-neu in serum-free medium with PDGF and bFGF (growth factors commonly used for primary OPC proliferation), and HKUST-Oli-neu in horse-serum-containing medium. This difference may have contributed to the divergent karyotypic drift observed between the two stocks. This cell line was originally established by J. Trotter at the University of Mainz (Jung et al., 1995). The Bienko–Crosetto lab received the Trotter P10, Trotter P23 and HKUST P41 stocks from Prof. G. Castelo-Branco at Karolinska Institutet for analysis.

### Sequencing library preparation

We extracted genomic DNA using the DNeasy Blood & Tissue Kit (Qiagen, cat. no. 69504) and prepared whole-genome sequencing (WGS) libraries using the NEBNext Ultra II FS DNA Library Prep Kit for Illumina according to the manufacturer’s instructions. We sequenced the libraries on the Illumina platform in 150-cycle paired-end mode.

We prepared GPSeq libraries following our previously described protocol (Girelli et al., 2020). In brief, we seeded cells on coverglass and fixed them in 4% paraformaldehyde. After permeabilisation with Triton X-100, HCl and liquid nitrogen treatment, we digested cells at distinct time points using DpnII restriction enzyme, ligated a sequencing adapter to the digested overhangs and prepared sequencing libraries. We sequenced the libraries on the Illumina platform in 75-cycle single-end mode.

For Hi-C, we fixed 2 million cells in 2% paraformaldehyde and prepared sequencing libraries using the Arima Hi-C kit according to the manufacturer’s instructions.

### DNA-FISH and imaging

We designed DNA-FISH probes targeting various genomic loci using our previously published iFISH pipeline (Gelali et al., 2019). We appended probe-specific barcode pairs to each oligo and ordered the full set as an oligopool (Twist Bioscience). The genomic coordinates and oligo sequences of all FISH probes used in this study are available in Supplementary Table 2. We amplified individual probes by PCR using probe-specific primers complemented with a readout sequence at the 5′ end and a T7 promoter sequence at the 3′ end, using PowerUp SYBR Green Master Mix (Thermo Fisher Scientific, cat. no. A25776). We purified the PCR products with 1.8× AMPure XP magnetic beads (Beckman Coulter, cat. no. A63882) and used them as templates for in vitro transcription (IVT) using the HiScribe T7 Quick High Yield RNA Synthesis Kit (New England Biolabs, cat. no. E2050S). We purified the amplified RNAs with 1.8× RNAClean XP magnetic beads (Beckman Coulter, cat. no. A63987) and converted them into single-stranded DNA (ssDNA) by reverse transcription using Maxima H Minus Reverse Transcriptase (Thermo Fisher Scientific, cat. no. EP0752), followed by RNA hydrolysis under alkaline conditions. We purified the ssDNA probes using the Monarch PCR & DNA Cleanup Kit (New England Biolabs, cat. no. T1030L).

To perform DNA-FISH, we fixed cells grown on coverslips in 1× PBS/4% PFA for 10 min at room temperature, followed by quenching with 1× PBS/125 mM glycine for 5 min at room temperature. We permeabilised the cells in 1× PBS/0.5% Triton X-100 for 20 min at room temperature, followed by two washes with 1× PBS/0.05% Triton X-100. We incubated the cells in 0.1 N HCl for 5 min at room temperature, followed by two washes with 1× PBS/0.05% Triton X-100. We then equilibrated the cells in FPS buffer containing 50% formamide (Thermo Fisher Scientific, cat. no. AM9344), 50 mM sodium phosphate buffer (Thermo Fisher Scientific, cat. no. J60158-AP) and 2× SSC overnight at room temperature. The next day, we incubated the cells for 1 h at room temperature in pre-hybridisation buffer containing 50% formamide, 5× Denhardt’s solution (Thermo Fisher Scientific, cat. no. 750018), 1 mg/ml tRNA from *E. coli* (Sigma-Aldrich, cat. no. R1753), 100 µg/ml salmon sperm DNA (Thermo Fisher Scientific, cat. no. 15632011), 0.2 mg/ml BSA (Thermo Fisher Scientific, cat. no. AM2616) and 2× SSC. We mixed the ssDNA FISH probes at a ratio of 1:10 with 1.1× DNA hybridisation buffer (2.2× SSC, 5.5× Denhardt’s solution, 11% dextran sulfate, 55% formamide) to a final concentration of 0.05 nM per oligo per probe. We sealed the coverslips in the hybridisation mix on microscope slides with rubber cement. Once cured, we denatured the coverslips at 75 °C for 1 min on a heating block, then transferred the slides to a humidity chamber for hybridisation overnight at 37 °C. The next day, we released the coverslips and washed them in 2× SSC/0.2% Tween-20 twice, followed by 0.2× SSC/0.2% Tween-20 at 65 °C for 10 min. After washing with 2× SSC twice, we equilibrated the coverslips in FISH wash buffer (2× SSC/25% formamide) for at least 5 min at room temperature. We then hybridised the coverslips with fluorescently labelled readout oligos mixed with readout hybridisation buffer (2× SSC, 10% dextran sulfate, 25% formamide) at a ratio of 1:99 to a final concentration of 20 nM per readout oligo, and incubated overnight at 30 °C in a humidity chamber. The next day, we washed the coverslips in 2× SSC/0.2% Tween-20 twice, followed by 0.2× SSC/0.2% Tween-20 at 45 °C for 10 min. After washing with 2× SSC twice, we counterstained nuclei with 2× SSC/1 ng/µl Hoechst 33342 for 30 min at room temperature. After a final wash with 2× SSC, we mounted the coverslips in ProLong Glass Antifade Mountant (Thermo Fisher Scientific, cat. no. P36980) and let it cure overnight before imaging.

We hybridised Oli-neu cells and mESC with five DNA-FISH probes, each targeting a 25 kb window on chr5 (mm10): Probe 1 (32.150 Mb, Alexa Fluor 700), Probe 2 (34.150 Mb, ATTO 647N), Probe 3 (35.050 Mb, ATTO 542), Probe 4 (35.600 Mb, Alexa Fluor 594) and Probe 5 (38.525 Mb, IRDye 800CW; Oli-neu only). We used Probe 3, which lies in a two-copy region in both cell lines by WGS, as the diploid control. We acquired widefield z-stacks on a custom-built Nikon Eclipse Ti2 inverted wide-field microscope equipped with a Plan Apochromat Lambda 100×/1.45 oil-immersion objective (Nikon) and an Andor iXon Ultra 888 EMCCD camera (Oxford Instruments), with five fields of view per sample (pixel size 65.2 nm, z-step 0.3 µm), using the same exposure times for both samples.

## Computational Methods

### Sequencing data analysis

We aligned all Oli-neu and mESC datasets to mm10. For public data preprocessing we used community Nextflow pipelines with Docker containers and fixed pipeline releases. We called copy number from filtered alignments in all cases, not from peaks.

### WGS preprocessing and analysis

We sequenced six in-house WGS libraries: four paired-end at 150 bp (KI-Oli-neu working stock, Trotter P10, Trotter P23 and HKUST-Oli-neu P41) and two single-end at 151 bp (Oli-neu CD16 and mESC CD15 from the Bienko–Crosetto lab). For copy-number analysis, we used read 1 only from paired-end libraries, as read depth in genomic bins is sufficient for CN inference. Where a library was distributed across lanes we concatenated the lanes first. We trimmed adapters with cutadapt (Martin, 2011; ‘-a AGATCGGAAGAG -m 20’) and aligned reads to the Ensembl GRCm38 primary assembly (release 95, relabelled to UCSC ‘chr’ names) with Bowtie2 (Langmead and Salzberg, 2012) in end-to-end mode (‘--very-sensitive -L 30 --score-min L,-0.6,-0.2’). We retained primary, non-chimeric alignments with MAPQ ≥ 40 and discarded mitochondrial reads. We processed WGS data at 25 kb bin resolution. We identified differentially amplified regions on chr5 as bins where the KI working stock log₂ ratio exceeded the mean of P10 and P23 by more than 0.8. We required each region to span at least 75 kb (3 bins) with the KI working stock log₂ ratio above 0.5, allowing gaps of up to 100 kb.

### ChIP-seq preprocessing and analysis

We processed eight single-end libraries from GSE115241 (three histone marks and matched input, control and PRMT5-knockdown) with nf-core/chipseq 2.1.0 (Ewels et al., 2020), aligning with BWA-MEM (Li, 2013). We trimmed reads with Trim Galore! (Krueger, 2015), removed duplicates and multi-mapping reads, and discarded reads overlapping the ENCODE mm10 blacklist v2.0. We processed two single-end H3K27ac libraries from GSE115929 with the same pipeline.

### ATAC-seq preprocessing and analysis

We processed six paired-end libraries from GSE115929 (siCtr and siPadi2, three replicates each) with nf-core/atacseq 2.1.2 (Ewels et al.,

2020; BWA-MEM to mm10), removing mitochondrial reads and blacklist regions. We called peaks with MACS2 (Zhang et al., 2008; broadPeak mode) and summed peak significance (−log₁₀ q-value) per 100 kb bin for dose–response analysis.

### Hi-C preprocessing and analysis

We generated three Hi-C libraries — two Oli-neu replicates (WHY1, WHY2) and one mESC (KG112) — using the Arima protocol. We processed them with nf-core/hic 1.3.0 (Ewels et al., 2020; which wraps HiC-Pro, Servant et al., 2015), aligning to mm10 with Bowtie2 and the Arima digestion settings (`--digestion arima`; restriction sites ‘^GATC,G^ANT’). We kept pairs at MAPQ ≥ 10 and removed duplicates and multi-hits. We built contact maps at multiple resolutions and balanced them with `cooler balance` (Abdennur and Mirny, 2020). The analysis uses the 40 kb balanced maps. For the multi-assay contact map (Figure 3B), we displayed the mean of two replicates as ln(1 + raw counts) at 40 kb resolution.

### CAGE expression analysis

We downloaded CAGE transcription start site (CTSS) BigWig files for KI-Oli-neu (GSM3852795–797, n = 3) and mESC (GSM3852792–794, n = 3) from GSE132191. We aggregated CTSSs to gene-level raw counts using CAGEfightR (Thodberg et al., 2019) and computed differential expression with DESeq2 v1.42.1 (Love et al., 2014) (Oli-neu vs mESC). Each gene was assigned the copy number of the CBS segment overlapping its midpoint (CD16 WGS, 25 kb bins). Genes on chr5 or chr15 with log₂ ratio > 1.0 were classified as amplified-bin genes. To correct for CN-driven expression inflation, we first estimated how much copy number inflates expression by fitting an ordinary least squares (OLS) regression of differential expression (DE) log₂FC on segment log₂ ratio for amplified-chromosome genes (chr5 + chr15, CN ≥ 3, n = 377), yielding a slope of β = 1.28. We then subtracted the expected dosage effect (β × segment log₂ ratio) from each gene’s observed log₂ fold-change. Genes that lost differential expression status after correction (adjusted p ≥ 0.01 or corrected log₂FC ≤ 0) were classified as dosage-driven. We performed GO enrichment analysis (g:Profiler; Raudvere et al., 2019; FDR < 0.05, GO:BP+MF+CC+KEGG+Reactome, background = 11,047 expressed genes) on both the original and CN-corrected gene lists to identify terms dependent on dosage-confounded genes.

### CUT&RUN and CUT&Tag preprocessing

We processed libraries from GSE163495 with nf-core/cutandrun 3.2.2 (Ewels et al., 2020), aligning to mm10 with Bowtie2. No matched IgG control was available (`--use_control false`).

### GPSeq preprocessing and radial position analysis

We processed in-house GPSeq libraries (BICRO293, KG54–KG58; BICRO299, KG77–KG82) with GPSeqNP (Girelli et al., 2020) executed through gpseq-nf, a Nextflow wrapper (https://github.com/wenjingk/GPSeqNP, release v0.2.0). GPSeqNP filters reads by sample barcode and restriction cut-site sequence, aligns them to mm10 with Bowtie2, groups reads by unique molecular identifier (UMI) to remove PCR duplicates, assigns each read to its nearest restriction cut site, and estimates radial centrality — a per-locus score derived from the relative frequency of cut-site reads, where loci closer to the nuclear lamina are cut more frequently. For CN profiling, we used the aligned BAM files as input to CNATrace. For the downstream confounding analysis, we computed GPSeq scores in 100 kb sliding windows (10 kb step) and averaged them across the two libraries. Scores represent nuclear radial position (higher = more central).

### RADICL-seq preprocessing and analysis

For CN profiling, GSE132190 deposits the DNA arm already demultiplexed and trimmed as single-end 26 bp reads. We aligned the genomic tags with Bowtie2 (‘--end-to-end -L 9‘, shortening the seed for 26 bp tags) and removed unmapped and secondary alignments. For the RNA–chromatin contact analysis, we used significant RNA–DNA contacts (FDR < 0.05, unique reads) provided by the original authors (Bonetti, Agostini et al., 2020) for Oli-neu (labelled mOPC in the original deposit, derived from the KI-Oli-neu working stock, 1% FA, GSE132190) and diploid mESC. We binned contacts into 100 kb genomic windows and defined distinct RNA species per bin as the count of unique RNA gene IDs with ≥ 1 significant contact in each bin.

### PCA of CN profiles

We re-binned CN profiles from all 47 DNA-based samples onto a genome-wide 1 Mb grid using overlap-weighted averaging of CBS segments. We standardised each bin to zero mean and unit variance (StandardScaler) and applied PCA (scikit-learn; Pedregosa et al., 2011).

### Genome-wide heatmap

We expanded CBS segments from 47 DNA-based samples onto a 25 kb genome-wide grid, retaining 96,149 informative bins after a >50% non-zero coverage filter. We clipped log₂ ratios to [−3, 4] and displayed them on a diverging colour scale (−1.5 to 3.5, centred at 0). Rows were ordered by Ward hierarchical clustering on Euclidean distance (scipy.cluster.hierarchy; Virtanen et al., 2020).

### Copy-number dose–response analysis

We classified chr5 bins into a diploid control group (log₂ ratio −0.25 to 0.25) and three amplified groups by WGS bin-level log₂ ratio thresholds (0.25– 1.5, 1.5–2.2, and >2.2; Bienko-lab stock CD16 WGS). We assigned CAGE π-value (log₂FC × −log₁₀ adjusted p-value), ATAC-seq summed peak significance, Hi-C log₂ observed/expected contact ratio, RADICL-seq distinct RNA species per 100 kb bin, and GPSeq score to each group by genomic position.

### CNATrace copy-number profiling

We generated all CN profiles in this study with CNATrace v0.6.5 (‘cnunify‘), aligned to mm10. For each sample, we counted reads in fixed-width genomic bins. For WGS profiles we used 25 kb bins with a mapping quality filter of MAPQ ≥ 20. For multi-assay CN profiles we used 25 kb bins. We filtered ATAC-seq at MAPQ ≥ 40 and all other BAM-based assays at MAPQ ≥ 20. We extracted Hi-C profiles from .cool marginals without a MAPQ filter.

We corrected GC-content bias with LOESS regression for all BAM-based assays. For WGS, GC correction was automatically skipped when GC-coverage correlation was weak (r² < 0.3), which was the case for all WGS samples in this study. We derived Hi-C CN profiles from raw (unbalanced) cis-contact marginals extracted from .cool files without GC correction. We computed corrected log₂ ratios relative to the genome-wide median bin count and segmented them by Circular Binary Segmentation (CBS, t-statistic threshold = 3.0, minimum segment size = 5 bins). We assigned integer CN states from segment-level log₂ thresholds (CN0 through CN5+). Full parameter details and threshold values are documented in the CNATrace repository.

### DNA FISH imaging analysis

We found that the Alexa Fluor 594 signal bled into the ATTO 542 channel (slope 0.106, offset +1 pixel in y, measured by regressing ATTO 542 on Alexa Fluor 594 intensity around the brightest nuclear maxima). We subtracted this bleed-through from the raw ATTO 542 stacks before further processing. Without the correction, most Probe 3 dots in Oli-neu coincided with Probe 4 dots. We then sharpened each channel by deconvolution with deconwolf 0.4.5 (Lehmann et al., 2024) using 25 iterations, Born–Wolf point-spread functions and NA 1.45. We segmented nuclei on the maximum-intensity projection of the Hoechst channel with StarDist 0.9.2 (Schmidt et al., 2018; ‘2D_versatile_fluo` model), and excluded nuclei that touched the image border, were smaller than 30 µm², or had a solidity below 0.9. We determined cell-cycle stage from the total Hoechst signal scaled to the G1 peak (G1 < 1.25, G2 > 1.75) and restricted all quantification to G1 nuclei (55 Oli-neu and 132 mESC). We detected FISH dots in 3D with Big-FISH 0.6.2 (Imbert et al., 2022) using a Laplacian-of-Gaussian filter. For each sample and channel, we applied the median of the per-field automated thresholds to all fields. We counted dots per nucleus without merging nearby dots, as merging dots closer than 500 nm changed counts by less than 0.5%.

For Oli-neu, we estimated the FISH copy number of each probe as twice the ratio of its mean dot count per G1 nucleus to that of the diploid control Probe 3. For mESC, where Probe 3 was detected less efficiently, we report the mean dot count per G1 nucleus directly. We obtained 95% confidence intervals from 2,000 bootstrap resamples of nuclei. Because dots at amplified probes varied more in brightness than single-copy dots, some likely represent several copies, so FISH counts at amplified probes are lower bounds. We also profiled WGS of the same Oli-neu (CD16) and mESC (CD15) stocks with CNATrace (25 kb bins, MAPQ ≥ 20) and computed the WGS copy number at each probe as 2 × 2^(log₂ ratio) of the overlapping segment. We compared FISH and WGS fold changes over Probe 3 by Spearman correlation.

For the example nuclei shown in the figures, we excluded nuclei containing debris in the Probe 3 channel (objects > 0.2 µm²) and chose, from each field, the nucleus whose dot counts were closest to the sample median, to show representative rather than extreme examples. For the diploid mESC control, the expected median is two dots per probe. We background-flattened the maximum-intensity projections with a 9-pixel top-hat filter and masked signal outside the nucleus.

### Copy-number profiles of public cell-line samples

To ask how often one cell-line name covers more than one karyotype, we needed copy-number profiles of the same lines from as many independent laboratories as possible. Every ChIP-seq study deposits a control library — an input, IgG, mock or whole-cell-extract sample — that is sequenced without enrichment and therefore reads out local copy number as low-pass WGS does. Control ChIP-seq is the most abundant class of public sequencing from cultured cells, spans sixteen years of deposits from thousands of laboratories, and carries the cell-line name the depositor used. We collected data from three sources. From ENCODE, we took every released human control ChIP-seq experiment with an unredacted GRCh38 alignment (1,512 experiments). From ChIP-Atlas (Oki et al., 2018), supplemented with control libraries deposited on ENA since 2024, we took human input-control experiments with at least five independent submissions per cell-type label (4,675 experiments after removing non-human and unalignable deposits). From the 4D Nucleome consortium, we took every Hi-C experiment set with a processed hg38 contact matrix (479 experiments), whose per-bin coverage provides the same CN read-out. In total, we collected 6,666 samples under 483 biosample labels, 256 of them cell lines.

Every sample was processed with one parameter set. For GEO experiments we aligned the FASTQ files with nf-core/chipseq (BWA) against GRCh38 and merged all runs of an experiment. For ENCODE we used the unfiltered BAM of the uniform pipeline. For 4DN we used the processed contact matrix (.mcool). We counted reads with mapping quality ≥ 30 in 50 kb bins and applied LOESS GC correction to every assay (CNATrace 0.7.2-dev). We then segmented the corrected bins and called copy-number states as described above (CNATrace 0.8.2), with the control-depleted mask described below in place of the ENCODE blacklist.

We excluded profiles with a quality warning and duplicate deposits, and call the remainder retained samples. We applied four quality flags. *Noisy*: the median absolute difference between adjacent autosomal bins is ≥ 0.30, or ≥ 0.20 with at least half of the altered genome in segments shorter than 3 Mb. *Fragmented*: noise ≥ 0.14 and either ≥ 60% of the altered genome lies in such short segments or the profile has ≥ 650 segments per Gb. *Low coverage*: reads reach fewer than 85% of the autosomal bins. *Baseline-offset*: the densest log₂ level sits ≥ 0.25 from zero, unless the genome is split between two levels that each hold ≥ 25% of the bins. Two runs of one cell line with identical staged and mapped read counts are the same library deposited twice. We kept the earliest deposit and marked the others as duplicates. We counted a sample’s laboratory as its GEO series (or its SRA BioProject for the 209 GEO samples without a series), its ENCODE laboratory, or its 4DN laboratory. We treated as cell lines the biosamples whose repository type is a cell line, a pluripotent, or a stem cell line.

### Control-depleted mask

At 50 kb resolution with a mapping-quality filter of 30, certain parts of the genome always appear as deletions in every library regardless of tissue type. These include centromeres and their flanks, the heterochromatin blocks of 1q12, 9q12 and 16q11, the acrocentric short arms, and large segmental-duplication clusters — regions where most reads are discarded because they map to multiple locations. We therefore built a mask from the data itself rather than using a published track. To build the mask, we selected 1,262 hg38 tissue, primary-cell and pluripotent stem-cell profiles that were largely diploid (non-diploid calls on less than 20% of the genome, four or more copies on less than 5%, and no quality warning). We excluded cell lines so that their real copy-number changes could not contaminate the mask. We grouped the selected profiles by tissue of origin and kept the 14 groups with at least 15 profiles each. Within each group, we called a 50 kb bin depleted when the group’s median log₂ ratio was below −0.4 or when more than half of the group had no reads in it. A bin entered the mask only when it was depleted in at least 75% of the tissue groups. This threshold ensures that regions no library can read are included, while tissue-specific deletions (such as the immunoglobulin loci in B cells or the T-cell receptor loci in T cells) are excluded. We merged depleted bins into regions, bridging gaps of up to 250 kb, dropped regions shorter than 300 kb, and restricted the mask to the autosomes. The resulting mask covers 123 regions spanning 281 Mb (9.8% of the autosomes). It contains 95% of the ENCODE hg38 blacklist v2, the entire UCSC centromere model and 98% of the assembly gaps, plus 103 Mb of assembled sequence that is depleted in every tissue. Masked bins are excluded from GC correction, median normalisation and segmentation, and are drawn blank in the output. We benchmarked the mask against DepMap copy-number calls (Tsherniak et al., 2017) for 3,267 cell-line profiles. The false-loss rate is the fraction of bins called as a deletion by CNATrace where DepMap reports no loss. Compared with no masking (per-bin agreement 0.729, false-loss rate 0.112) and the ENCODE blacklist v2 (0.749, 0.089), the control-depleted mask improved both metrics (0.761, 0.073).

### Stocks within a cell line

We define a stock as a group of samples of one cell line that share a copy-number genome that differs, over a substantial contiguous stretch of the autosomes, from the genome of other samples of the same line. We derived the stocks from the genome strip of each profile. The genome strip divides the autosomes into 225 buckets of about 14 Mb each, with more buckets assigned to longer chromosomes so that no bucket crosses a chromosome boundary. Each bucket is assigned the copy-number state of whichever segment covers the largest fraction of it. Buckets where segments cover less than a quarter of the length are omitted. For clustering we reduced each bucket to loss, neutral or gain (−1, 0, +1 relative to CN 2, with missing buckets set to 0).

Within each line we clustered the retained samples with Ward’s method (Euclidean distance). Because noisy profiles can form spurious groups, we defined the stocks on the line’s core only: the samples whose noise and whose share of short segments both lie at or below the line’s medians. We clustered the core with Ward’s method and cut the tree with the Dynamic Tree Cut hybrid method (Langfelder, Zhang and Horvath, 2008; ‘deepSplit’ 1, minimum cluster size the larger of 5 samples and 5% of the line, PAM stage respecting the dendrogram). We kept at most the five largest clusters that reach the minimum size and joined the remaining core samples to the nearest cluster centroid. For each pair of clusters we computed a consensus profile (the majority loss/neutral/gain state of its core members per autosomal bucket) and compared them. We merged two clusters when their consensus profiles disagreed on less than 3% of the autosomal buckets (about 90 Mb), counting only stretches of at least two consecutive differing buckets (about 27 Mb) so that scattered single-bucket differences, sex-chromosome dropout or the depth of a loss do not keep similar clusters apart. We then assigned each remaining retained sample to the stock whose centroid is nearest, subject to three checks. First, the sample must not disagree with the stock’s consensus on more than 20% of the autosomal buckets. For stocks whose own core members are more variable than this, we use the 90th percentile of core-member disagreement as the threshold instead, so that naturally variable stocks do not reject their own members. Second, for stocks whose consensus has at least ten buckets that differ from diploid, the sample must share at least half of those signature gains and losses. Third, a non-core sample must be clearly closer to one stock than to any other. If the distance to the nearest and second-nearest stock differs by less than 10%, the sample is left unassigned. Samples failing any of these checks remain unassigned. They are counted but not drawn in the stock heatmaps.

### Recurrent high-copy amplifications

We searched every cell line with at least 20 retained samples for amplifications at eight copies or more. In each line, we collected all called segments with log₂ ≥ 2.0 that are at most 20 Mb long on an autosome, across all retained samples. We merged overlapping segments and segments within 1 Mb of each other into candidate loci, and kept candidates seen in at least three samples. To ensure that calls do not depend on how any one profile was segmented, we scored every sample at every locus using its own bin-level data: the mean log₂ ratio over the bins of the locus. A sample was classed as a carrier at a mean log₂ ≥ 2.0 (eight copies or more), as free below 0.85 (under four copies), and as in between otherwise. We reported a locus as recurrent when it has at least 5 carriers, when the carriers make up at least 5% of the line’s retained samples, and when they come from at least 2 laboratories, so that a single laboratory’s deposit cannot define a locus on its own. We call an amplification fixed in a line when 90% or more of the line’s retained samples carry it. Each locus is annotated with the oncogene it contains, from a fixed list of 35 commonly amplified genes, or with the nearest of them within 15 Mb.

## Data and code availability

CNATrace source code: https://github.com/EBD-Sweden/CNATrace

CNATrace public database: https://cnatrace.ebdsweden.com

In-house sequencing data: GEO (accession numbers will be provided upon publication) Public sequencing data used in this study are listed in Supplementary Table 1.

Figure source data and scripts: Figshare (https://doi.org/10.17044/scilifelab.35148137)

## Acknowledgments

Computational resources for public sequencing data preprocessing were provided by the National Academic Infrastructure for Supercomputing in Sweden (NAISS) at the PDC Center for High Performance Computing, KTH Royal Institute of Technology, funded by the Swedish Research Council. We thank Jacqueline Trotter (Johannes Gutenberg University Mainz) for originally establishing the Oli-neu cell line and providing aliquots to the laboratories involved in this study, Karl Herrup (HKUST) for providing cells to the Leung laboratory, and Simon Elsässer (Karolinska Institutet) for providing the mESC cell line used in this study. We acknowledge Claude (Anthropic) for assisting with code development, documentation, and language refinement of this manuscript.

## Author Contributions

**Conceptualization:** W.K. **Software development:** H.H. **Software benchmarking:** S.L. **Web application development:** H.H. **Public data acquisition and preprocessing:** W.K. **Sequencing library preparation:** W.H.Y., K.G., E.A., K.C., J.T.M.A., J.Y.J.A., C.D. **FISH validation and analysis:** W.H.Y., G.S., W.K. **Formal analysis:** W.K. **Resources:** M. Bartosovic, G.C.-B., E.A., D.C.Y.L., P.C. **Visualization:** W.H.Y., B.A.M.B. and W.K. **Project administration:** N.C., M. Bienko and W.K. **Supervision:** M. Bienko and W.K. **Funding acquisition:** N.C., M. Bienko and W.K. **Writing – original draft:** W.K. **Writing – review & editing:** N.C., M. Bienko and W.H.Y., with contributions from all authors.

