## Supplementary Information for "CNATrace uncovers hidden karyotypic confounders in cell lines"

### Supplementary Figure 1

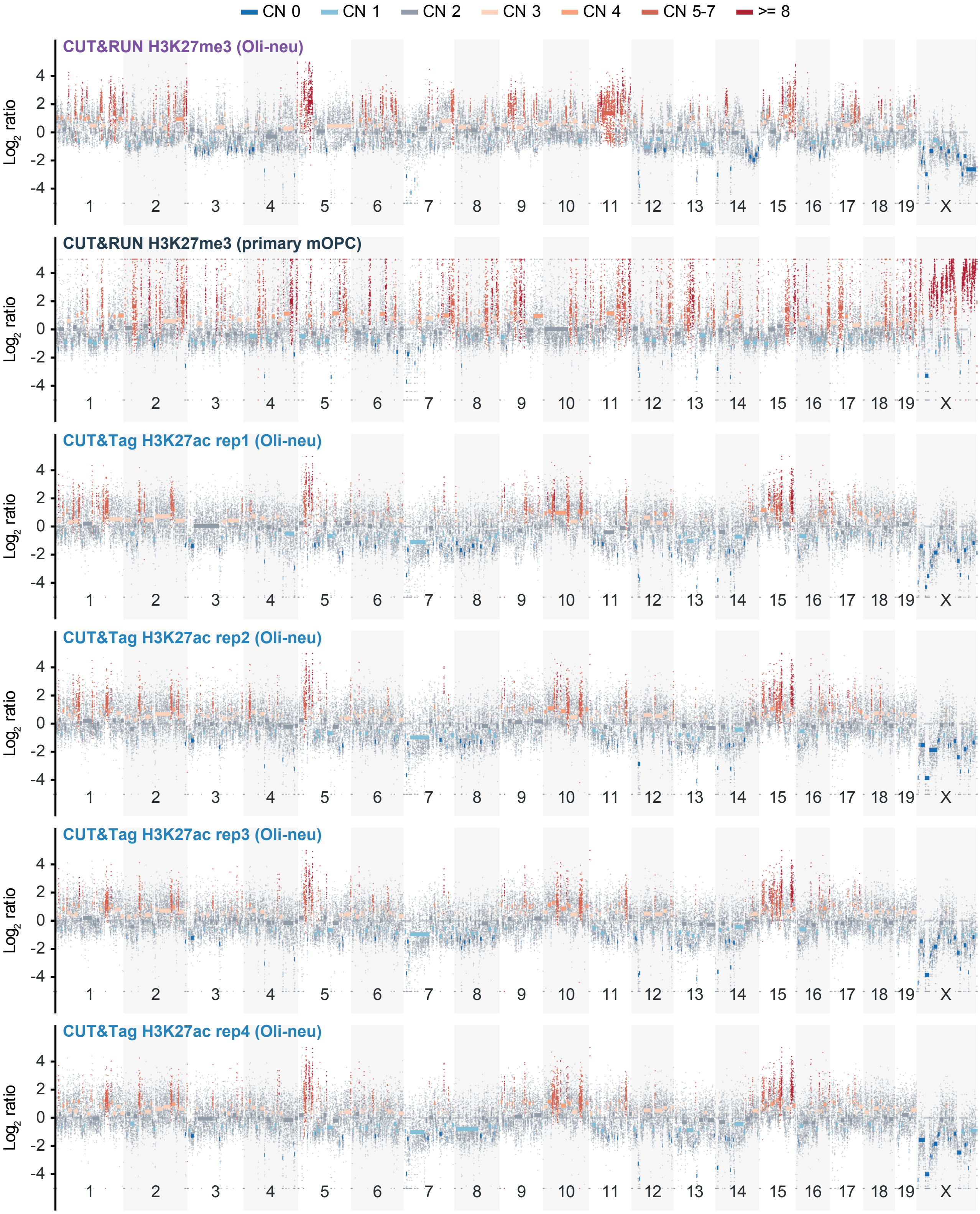

### Supplementary Figure 2

Genome-wide CN heatmap at 25kb resolution — all Fig 1 DNA-based assays
Segments expanded onto 25kb bins · 47 samples · 96,149 informative bins · Ward clustering

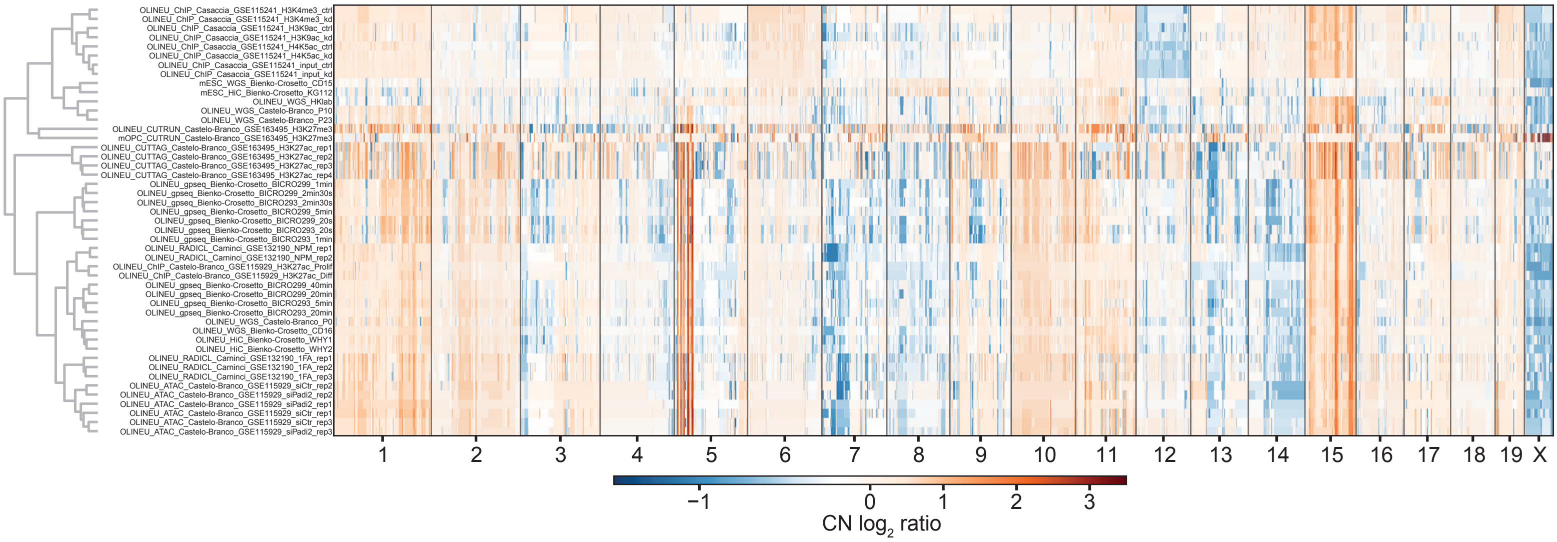

### Supplementary Figure 3

**A**

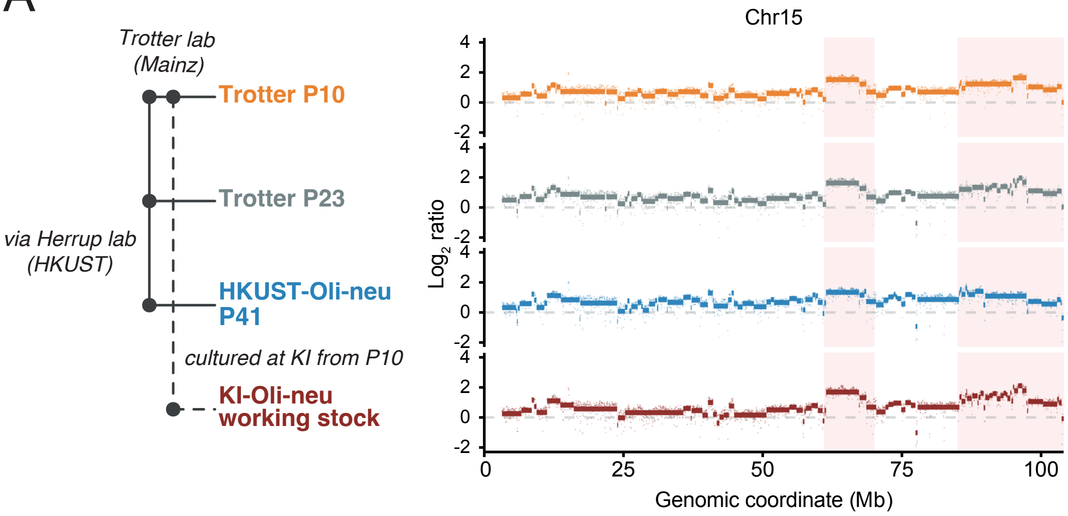



**B**

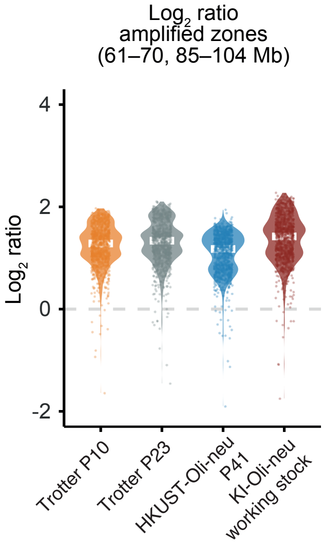

### Supplementary Figure 4

## A

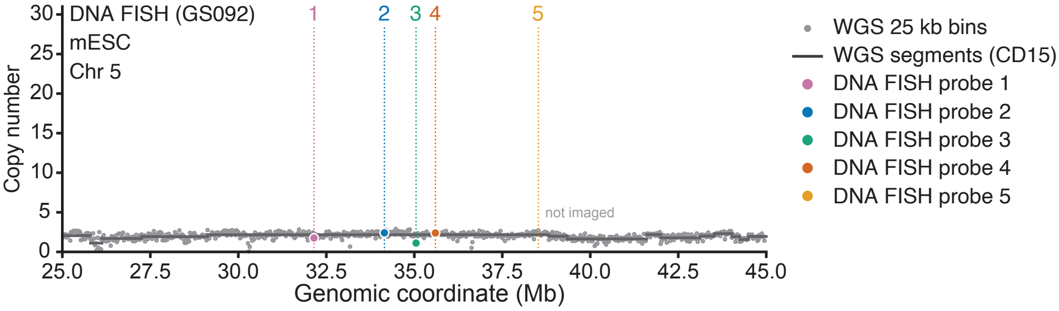



## B

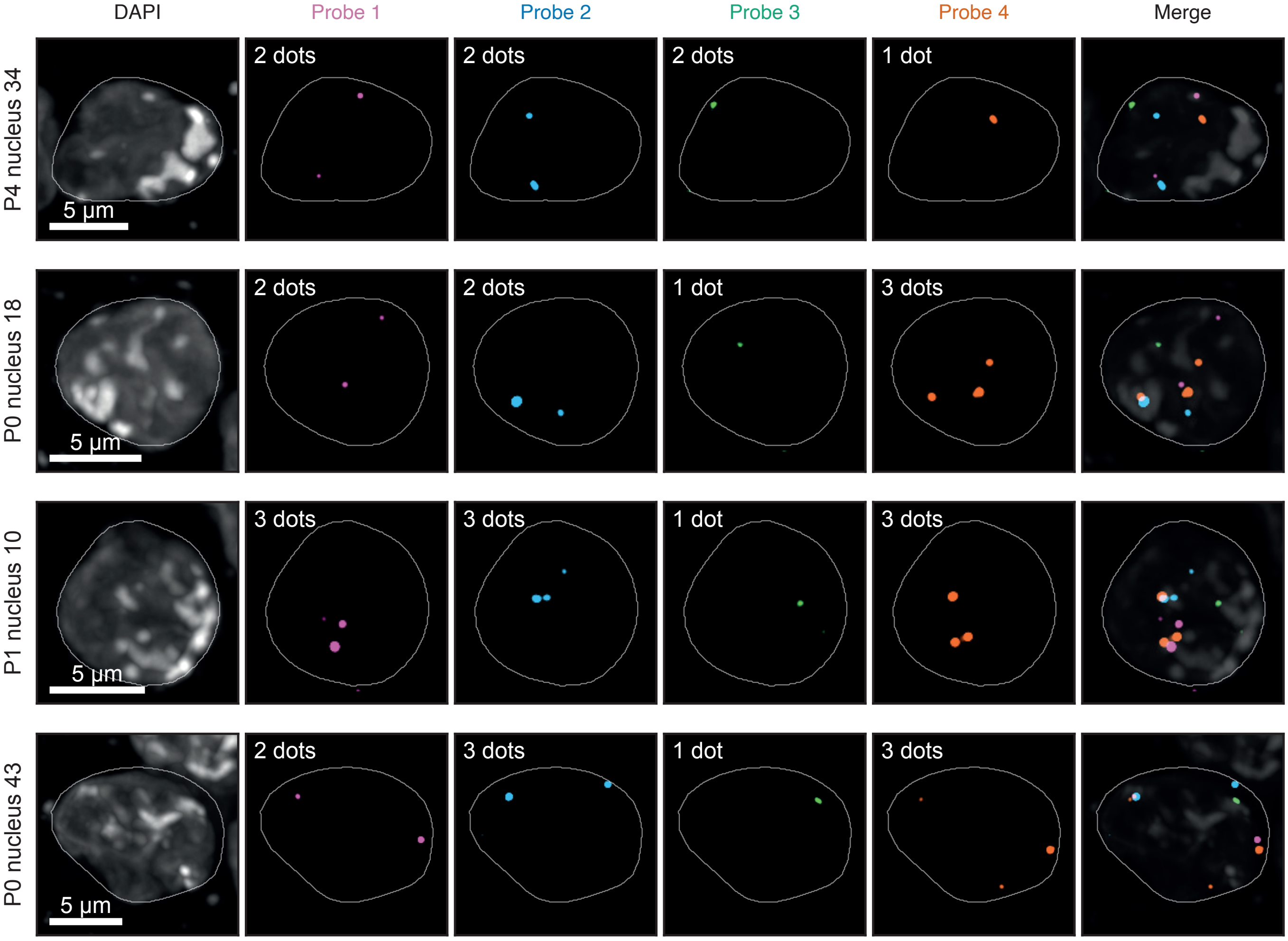

### Supplementary Figure 5

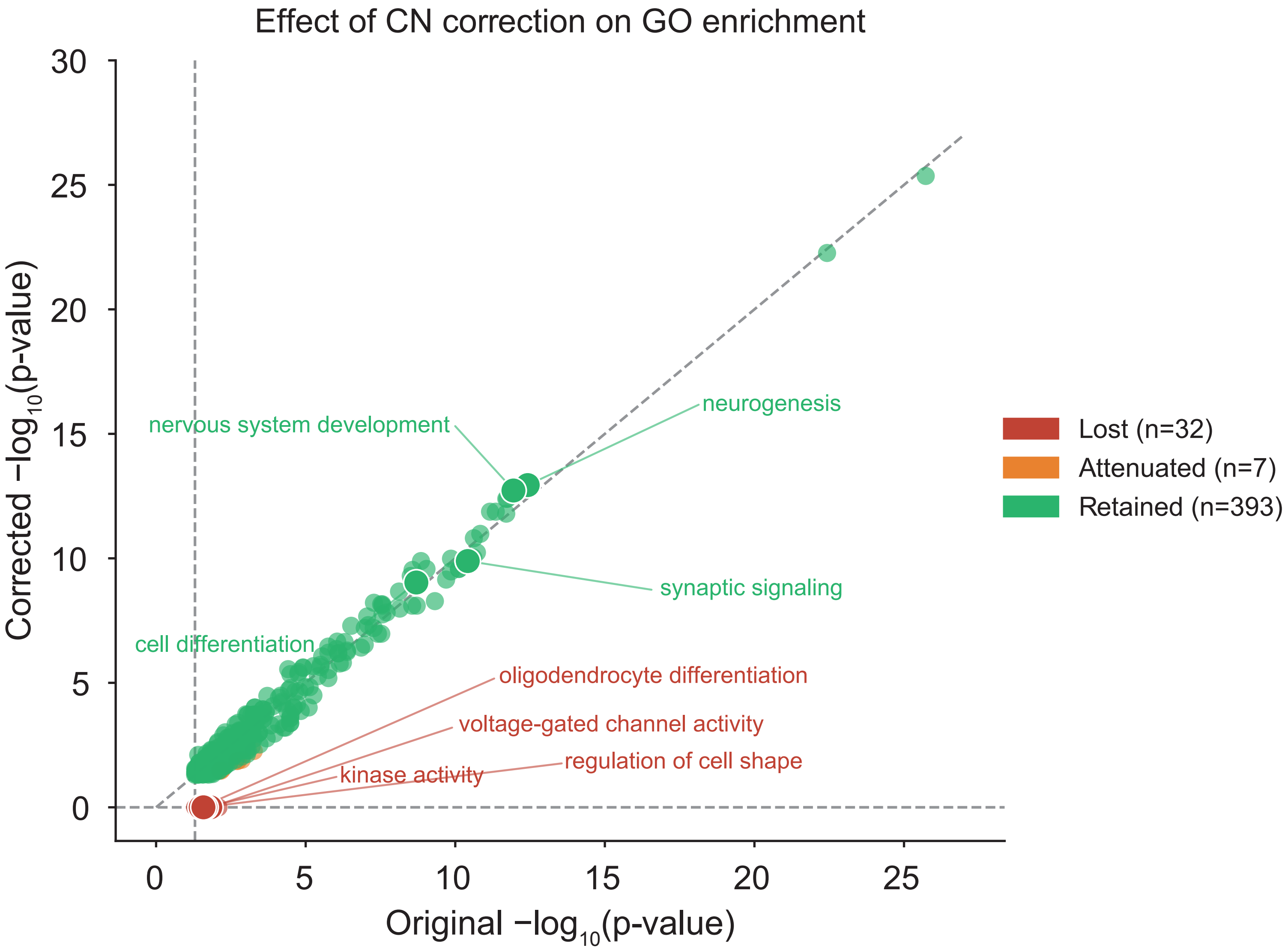

### Supplementary Figure 6

## A

**S1.1 HeLa: 88 clean samples in 3 stocks (44 unassigned not shown)**
**The stock consensuses differ in 39 regions ≥ 10 Mb, 1,032 Mb in all**

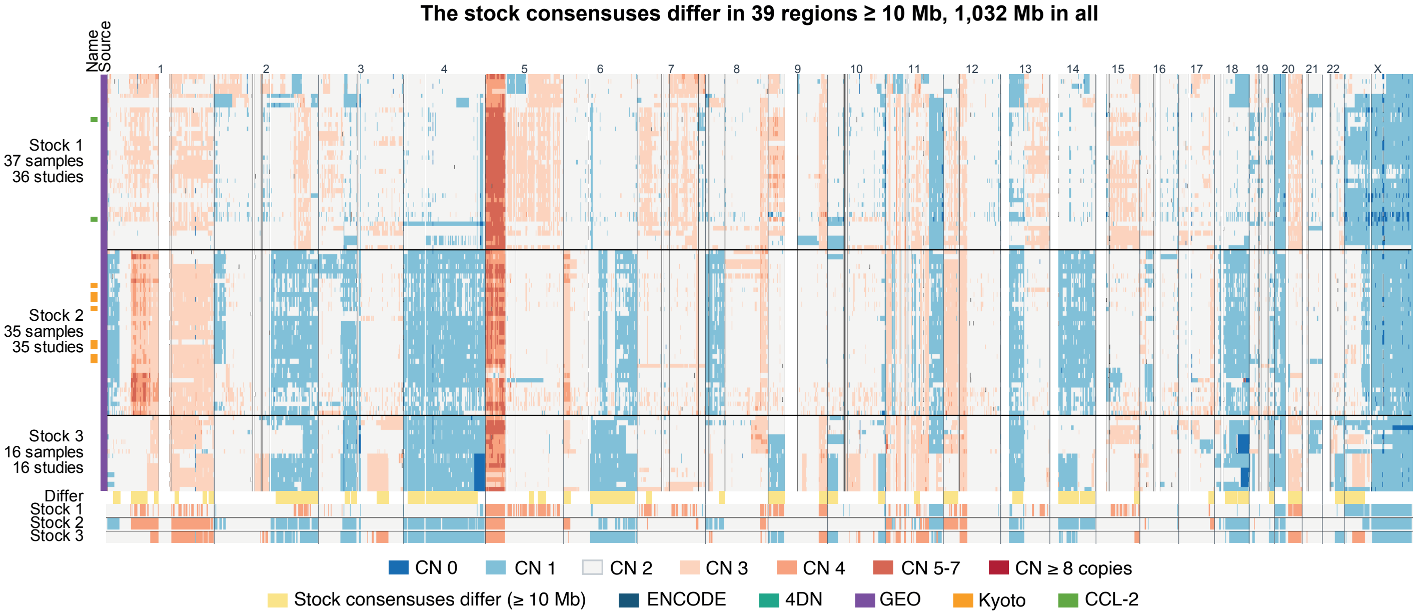



## B

**S1.2 HepG2: 88 clean samples in 2 stocks (9 unassigned not shown)**
**The stock consensuses differ in 24 regions ≥ 10 Mb, 802 Mb in all**

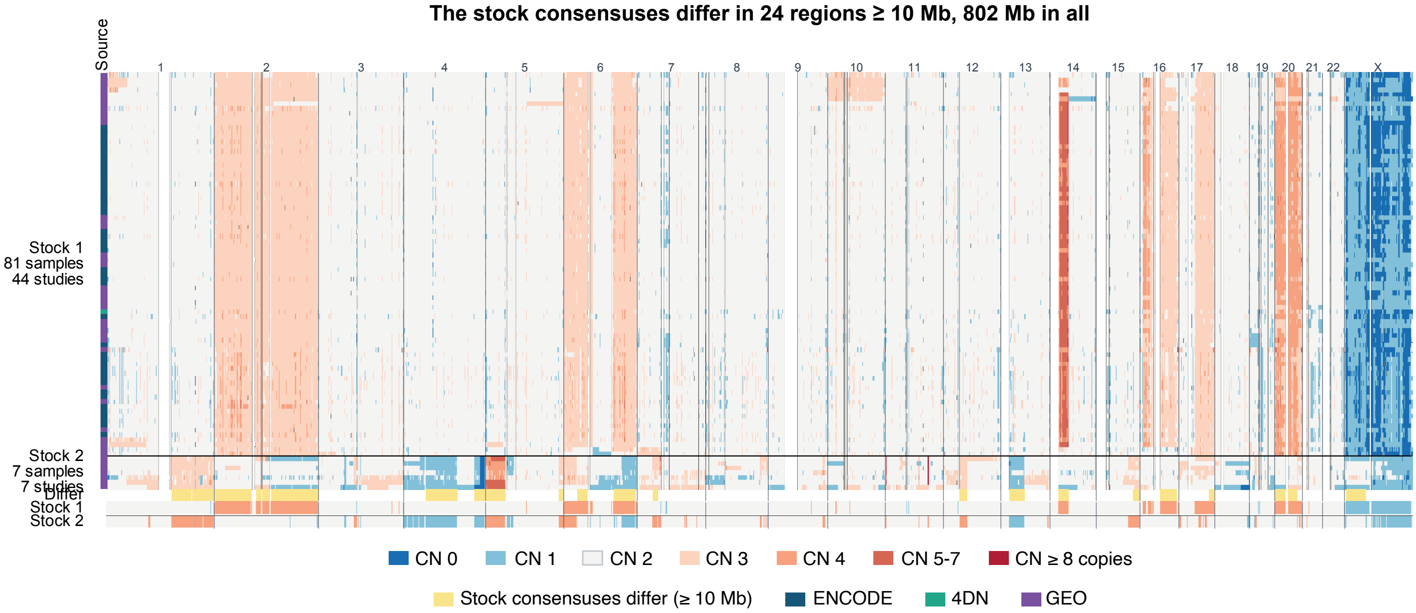



## C

**S1.4 MDA-MB-231: 42 clean samples in 3 stocks (37 unassigned not shown)**
**The stock consensuses differ in 31 regions ≥ 10 Mb, 536 Mb in all**

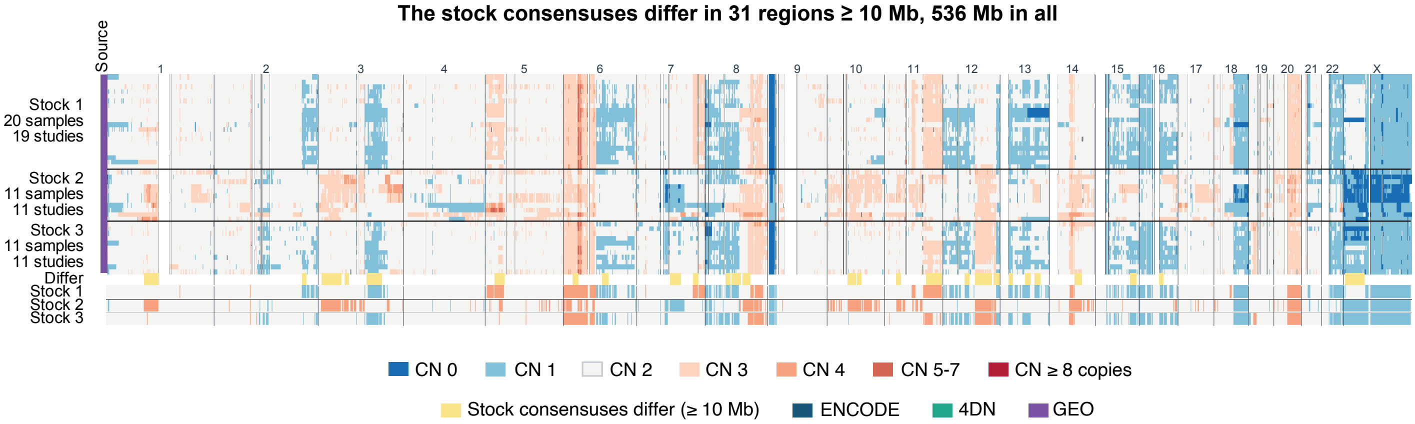

### Supplementary Figure 7

A

**S1.5 A549: 65 clean samples in 4 stocks (41 unassigned not shown)**
**The stock consensuses differ in 25 regions ≥ 10 Mb, 484 Mb in all**

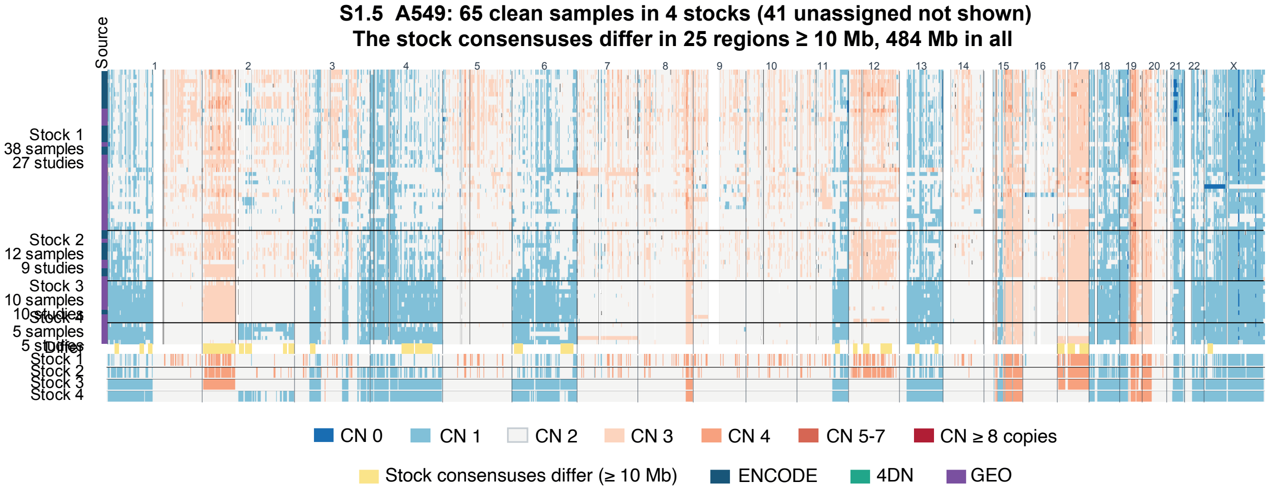


B

**S1.6 MCF-7: 197 clean samples in 3 stocks (51 unassigned not shown)**
**The stock consensuses differ in 19 regions ≥ 10 Mb, 390 Mb in all**

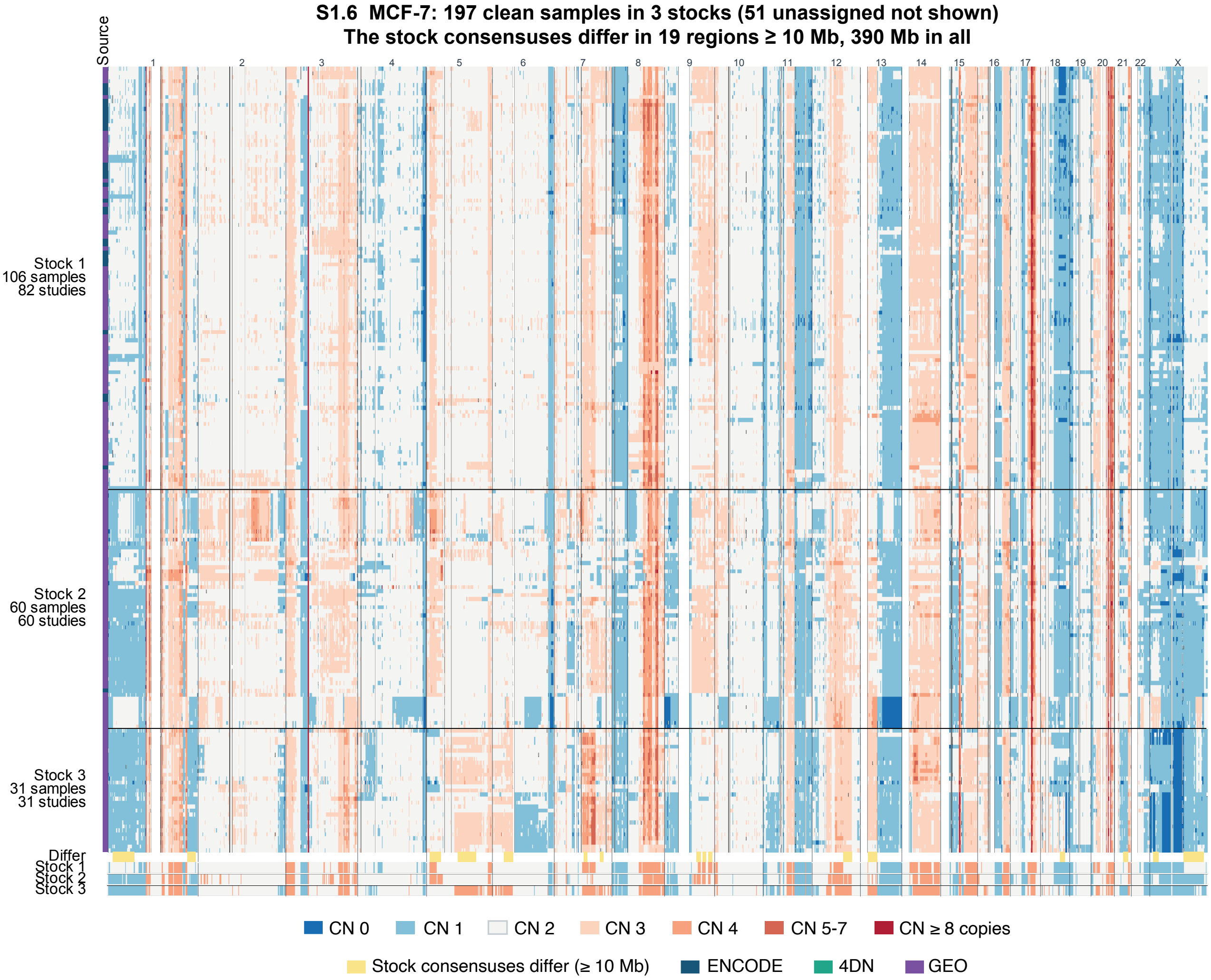


C

**S1.7 U2OS: 58 clean samples in 2 stocks (41 unassigned not shown)**
**The stock consensuses differ in 7 regions ≥ 10 Mb, 112 Mb in all**

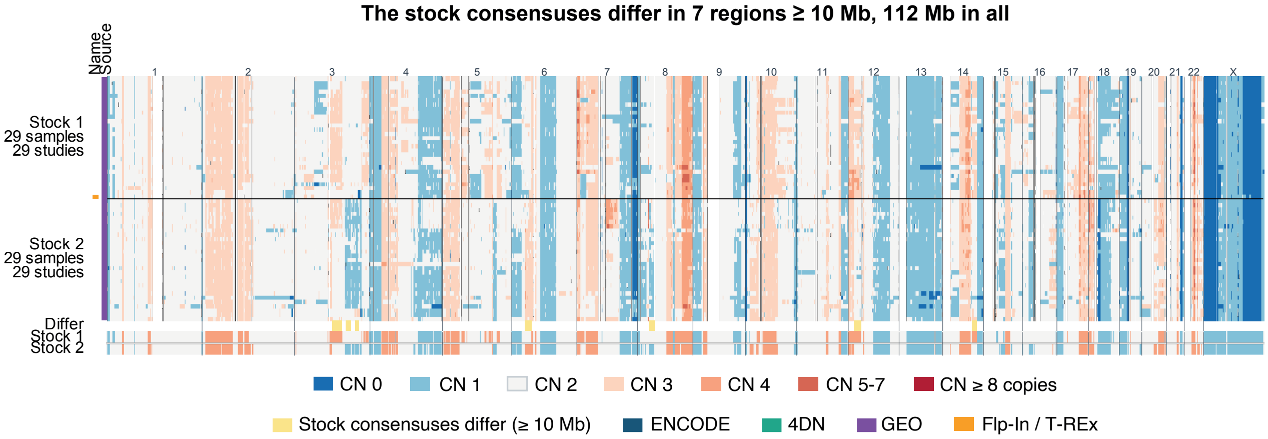

### Supplementary Figure 8

**A**

**S1.8 LNCaP: 72 clean samples in 2 stocks (8 unassigned not shown)**
**The stock consensuses differ in 3 regions ≥ 10 Mb, 74 Mb in all**

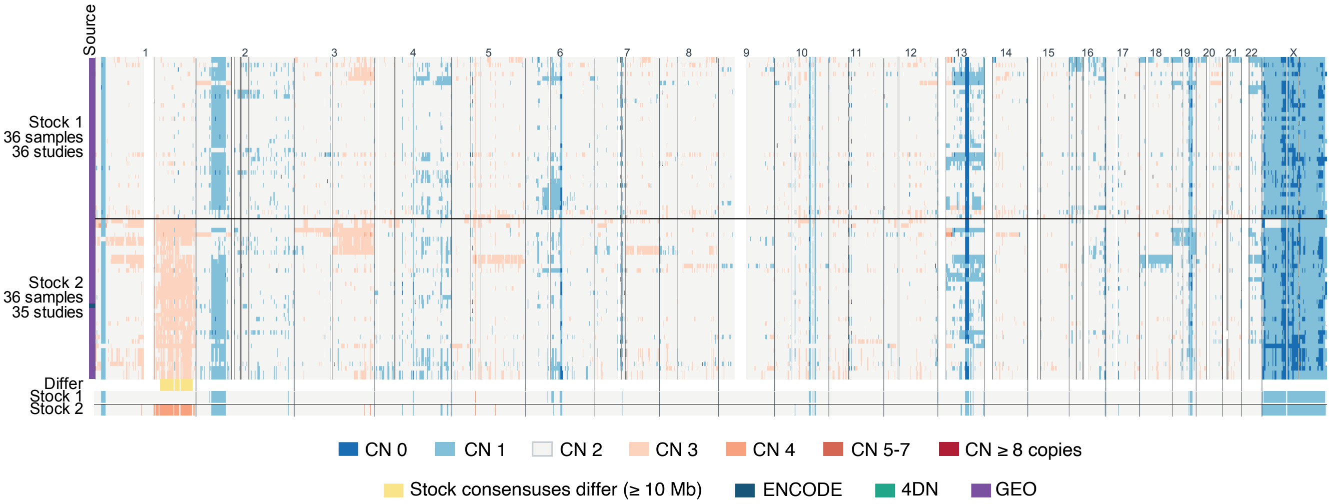



**B**

**S1.9 K562: 266 clean samples in 1 stocks (23 unassigned not shown)**
**The stock consensuses differ in 0 regions ≥ 10 Mb, 0 Mb in all**

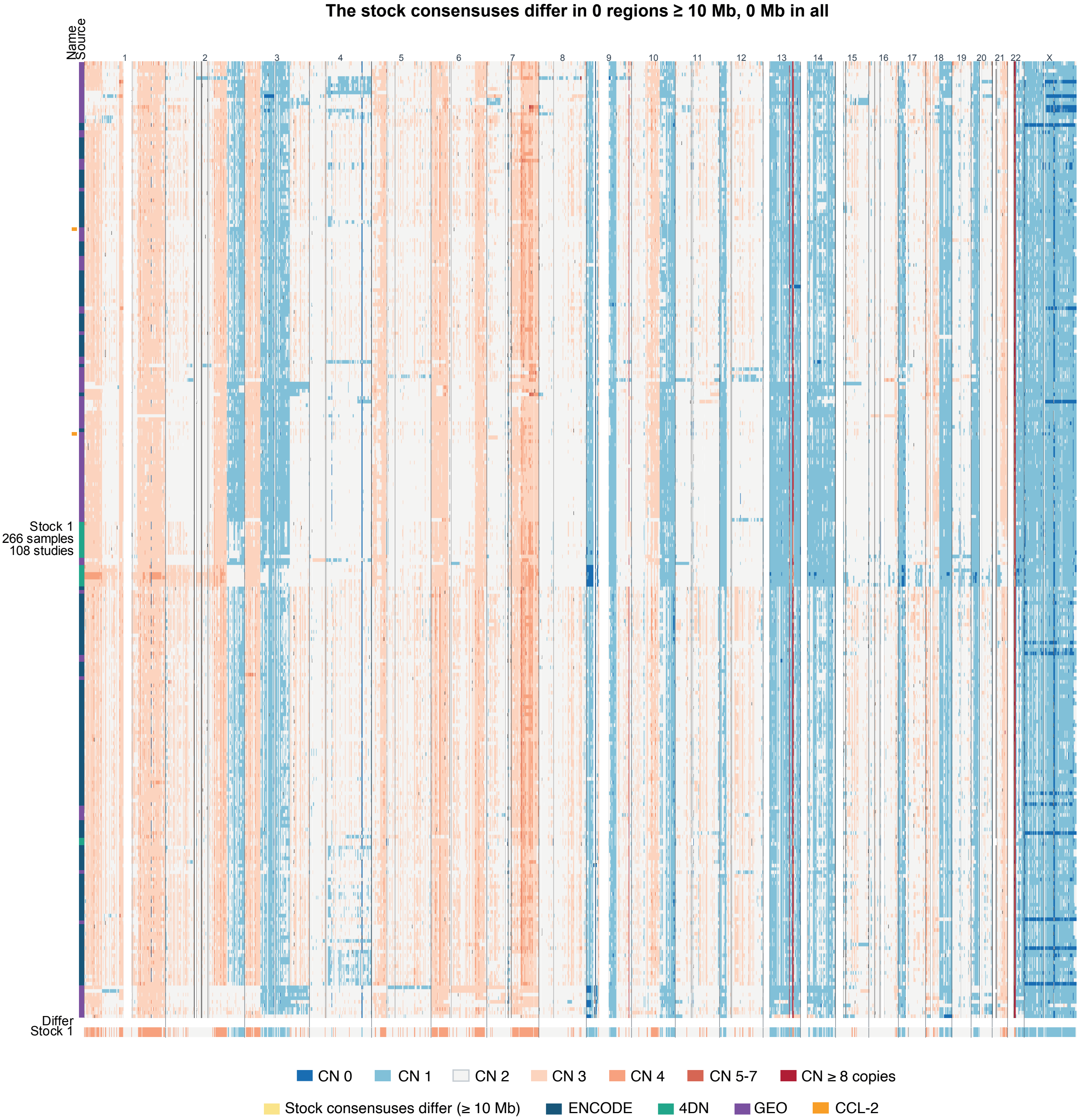

### Supplementary Figure 9

## A

**S1.10 HCT116: 207 clean samples in 1 stocks (5 unassigned not shown)**
**The stock consensuses differ in 0 regions ≥ 10 Mb, 0 Mb in all**

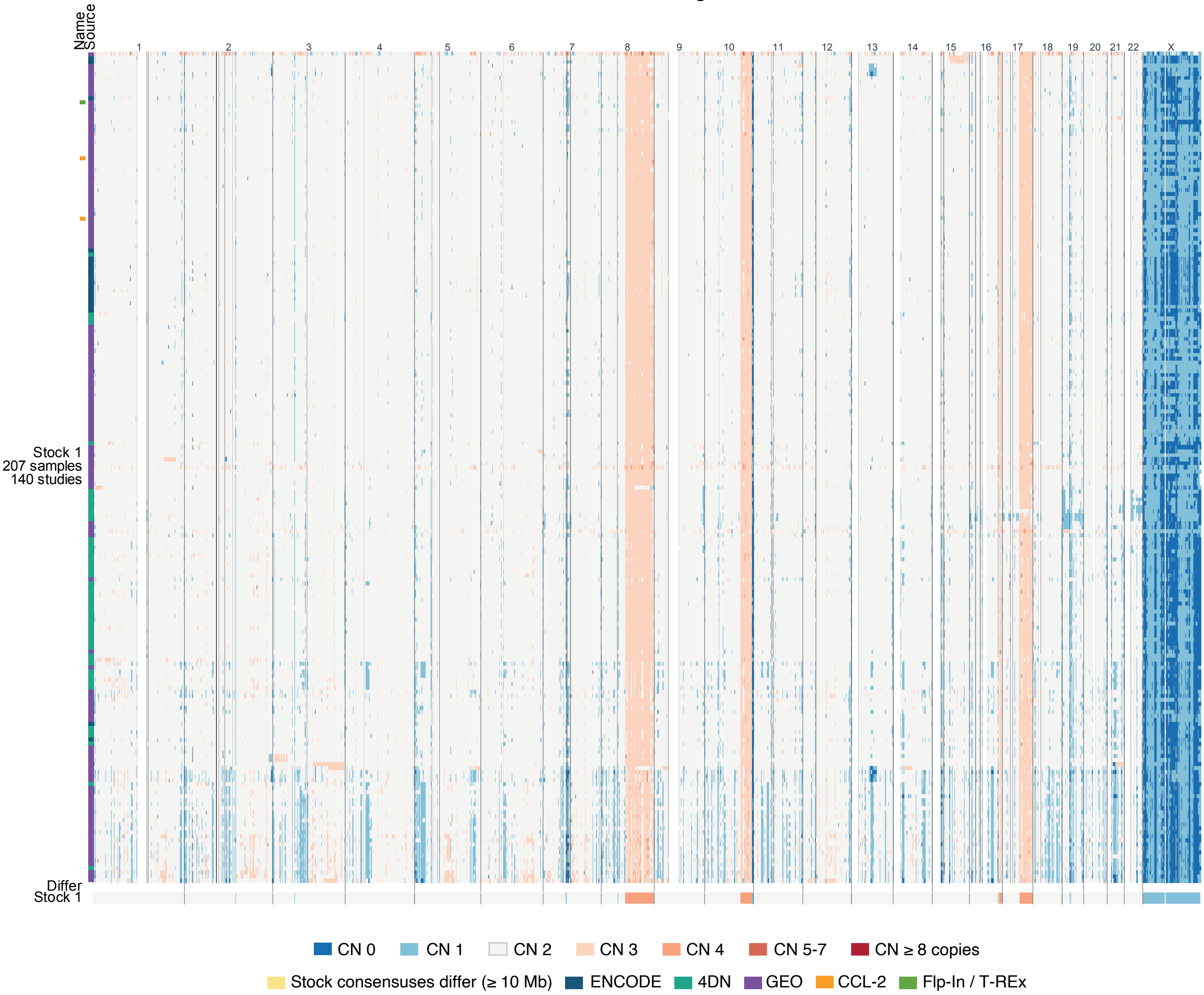



## B

**S1.11 HeLa-S3: 97 clean samples in 1 stocks (29 unassigned not shown)**
**The stock consensuses differ in 0 regions ≥ 10 Mb, 0 Mb in all**

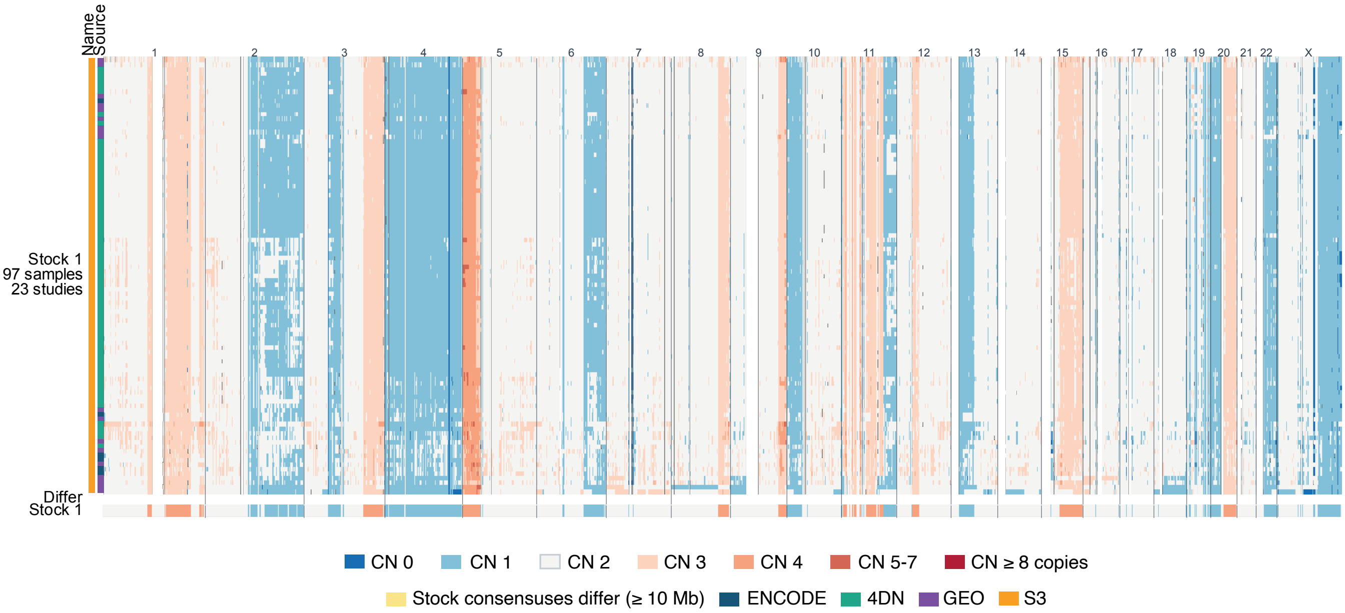

### Supplementary Figure 10

**A**

**S2.14 SH-SY5Y: chr7:133.7–133.9 Mb at ≥ 8 copies in 9 of 32 clean samples (9 labs) under 4 copies in 8, in between in 15**

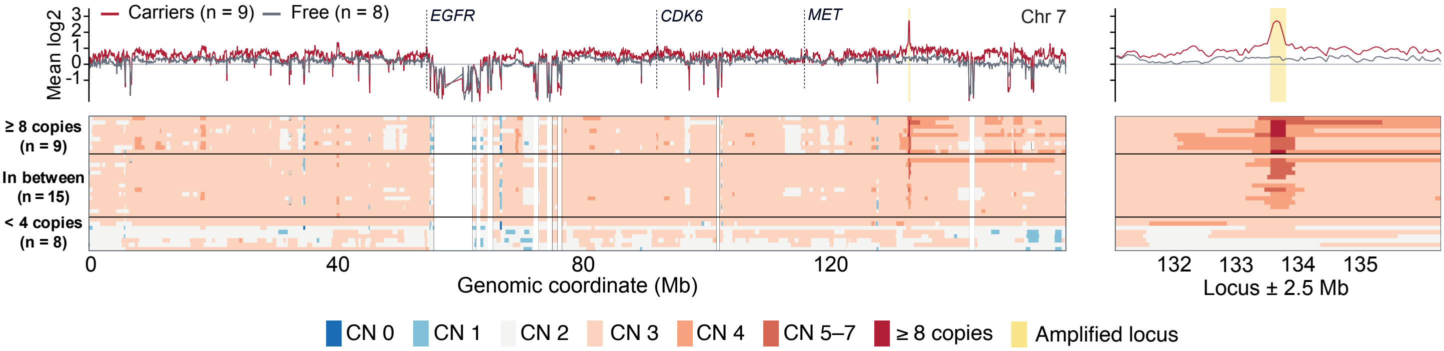


**B**

**S2.13 SW 480: chr7:107.2–107.5 Mb, near MET (9 Mb) at ≥ 8 copies in 7 of 20 clean samples (7 labs) under 4 copies in 4, in between in 9**

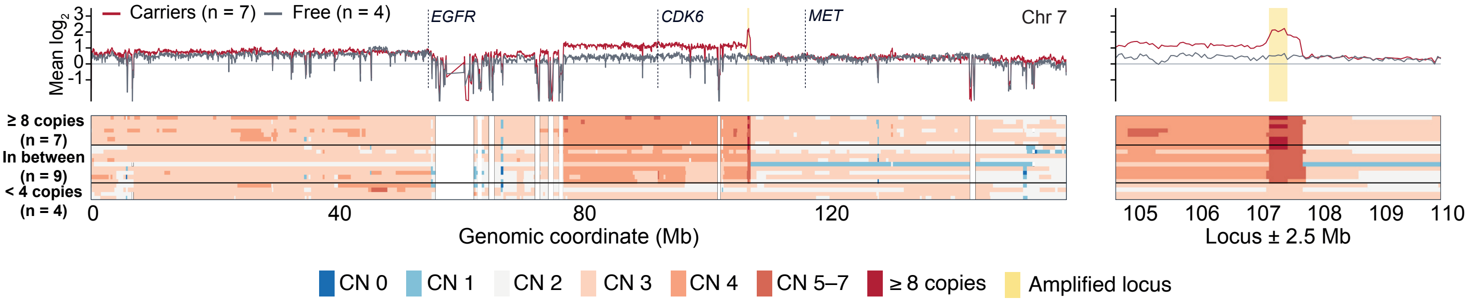


**C**

**S2.8 HuH-7: chr14:29.3–32.2 Mb, near NKX2-1 (6 Mb) at ≥ 8 copies in 8 of 21 clean samples (8 labs) under 4 copies in 3, in between in 10**

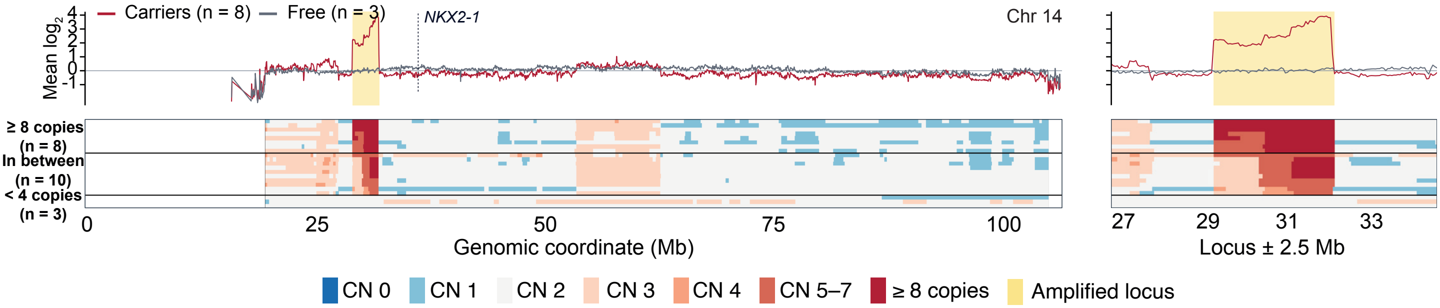


**D**

**S2.2 THP-1: chr1:39.5–43.8 Mb (MYCL) at ≥ 8 copies in 46 of 56 clean samples (46 labs) under 4 copies in 5, in between in 5**

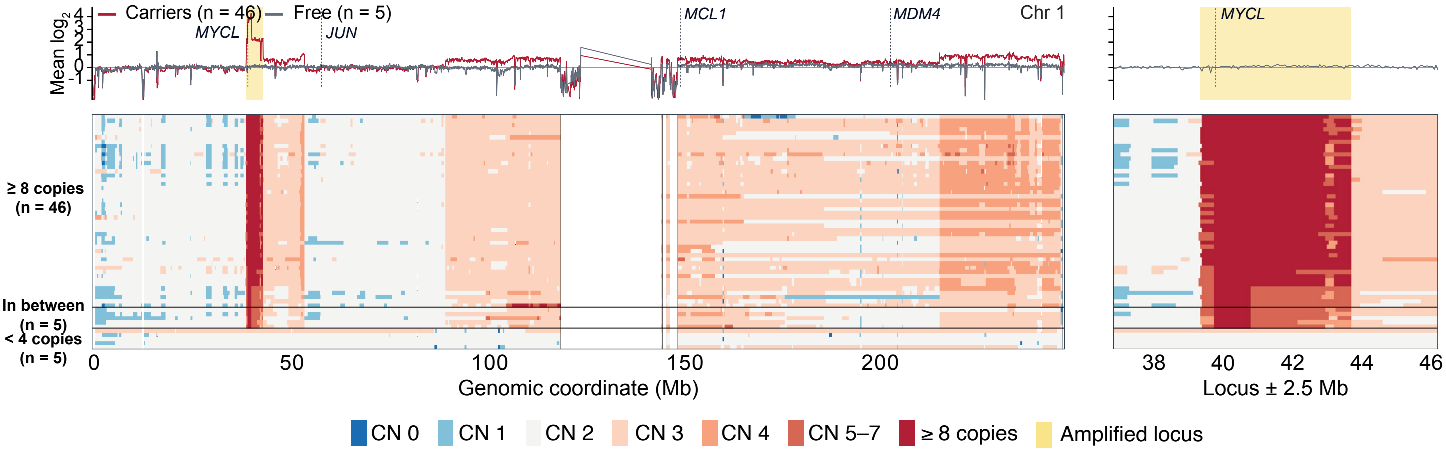

### Supplementary Figure 11

**A**

**S2.16 K562: chr9:130.7–131.4 Mb (ABL1) at ≥ 8 copies in 265 of 289 clean samples (120 labs) under 4 copies in 2, in between in 22**

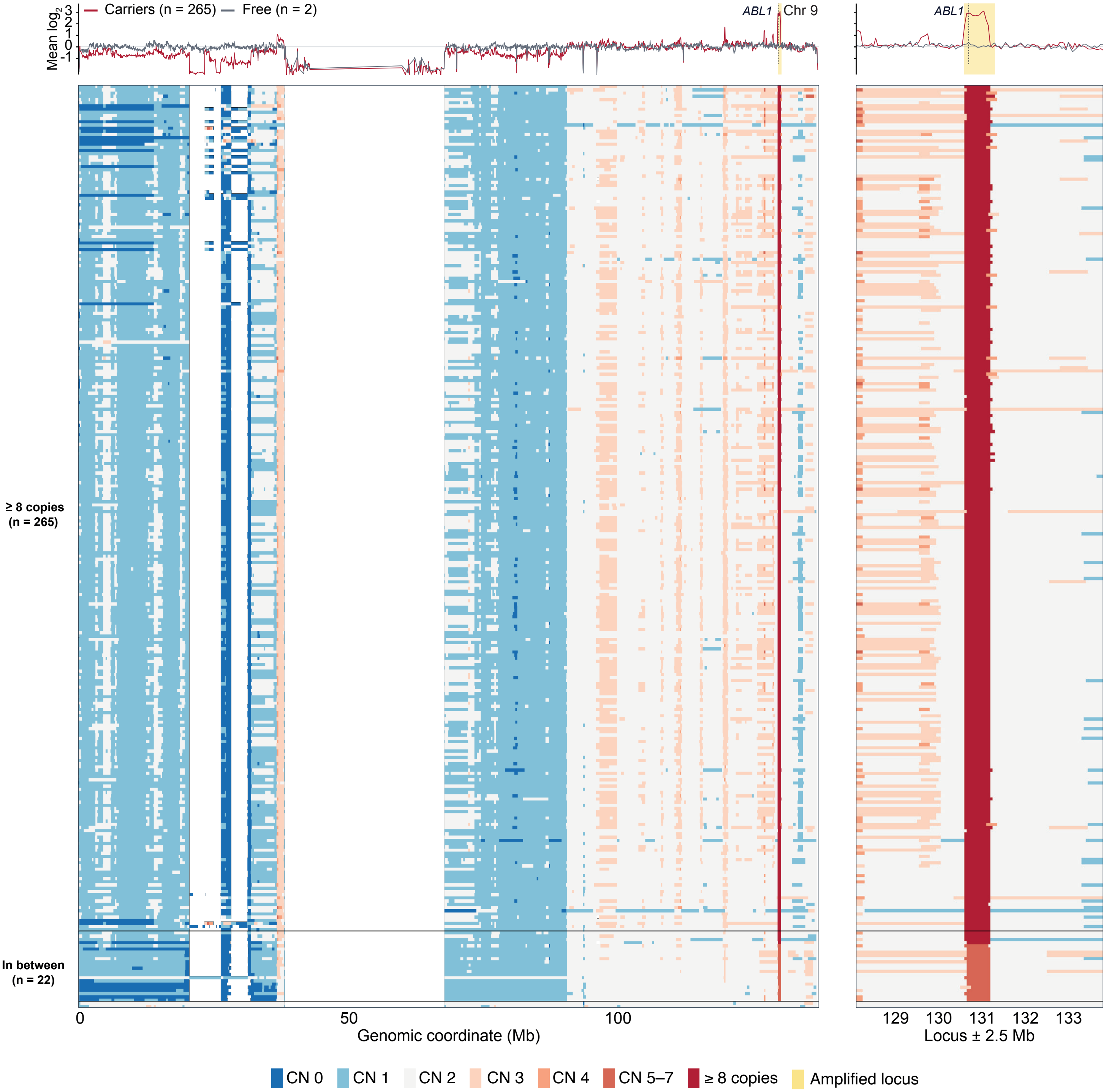



**B**

**S2.26 VCaP: chr6:20.2–20.9 Mb at ≥ 8 copies in 35 of 38 clean samples (35 labs) under 4 copies in 2, in between in 1**

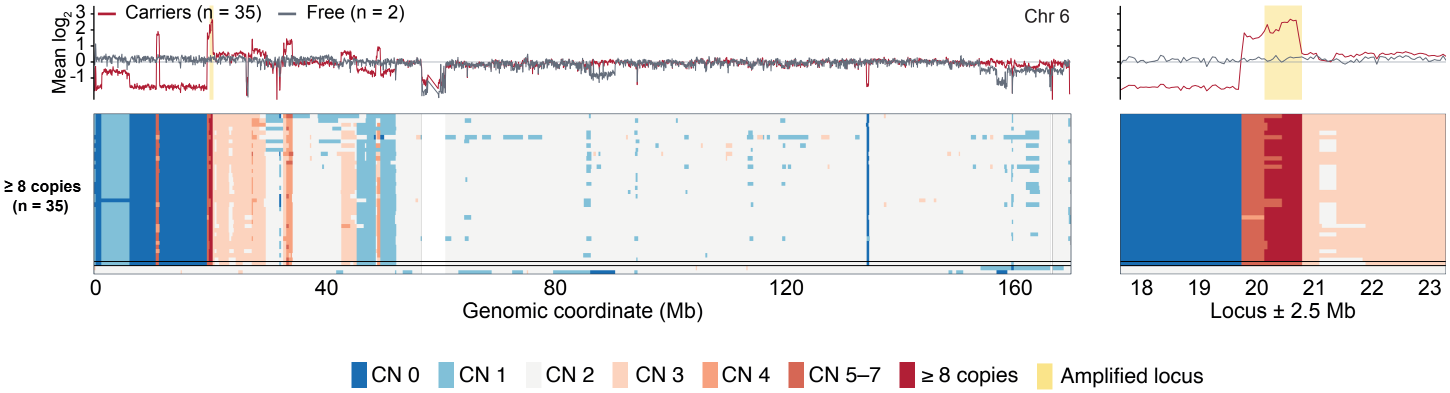

### Supplementary Figure 12

**A** **S2.30 HL-60: chr8:128.9–129.7 Mb, near MYC (2 Mb) at ≥ 8 copies in 22 of 23 clean samples (22 labs) under 4 copies in 0, in between in 1**

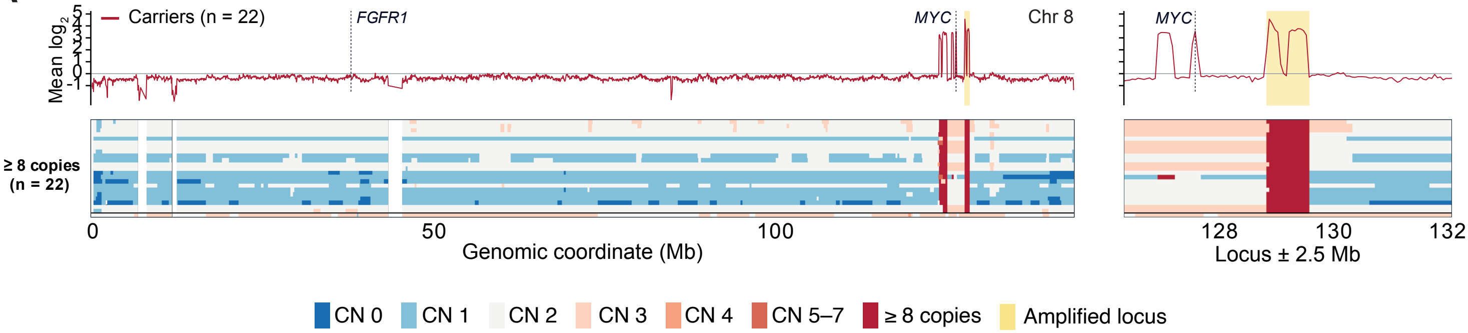



**B** **S2.24 MCF-7: chr15:49.4–54.3 Mb at ≥ 8 copies in 20 of 248 clean samples (20 labs) under 4 copies in 8, in between in 220**

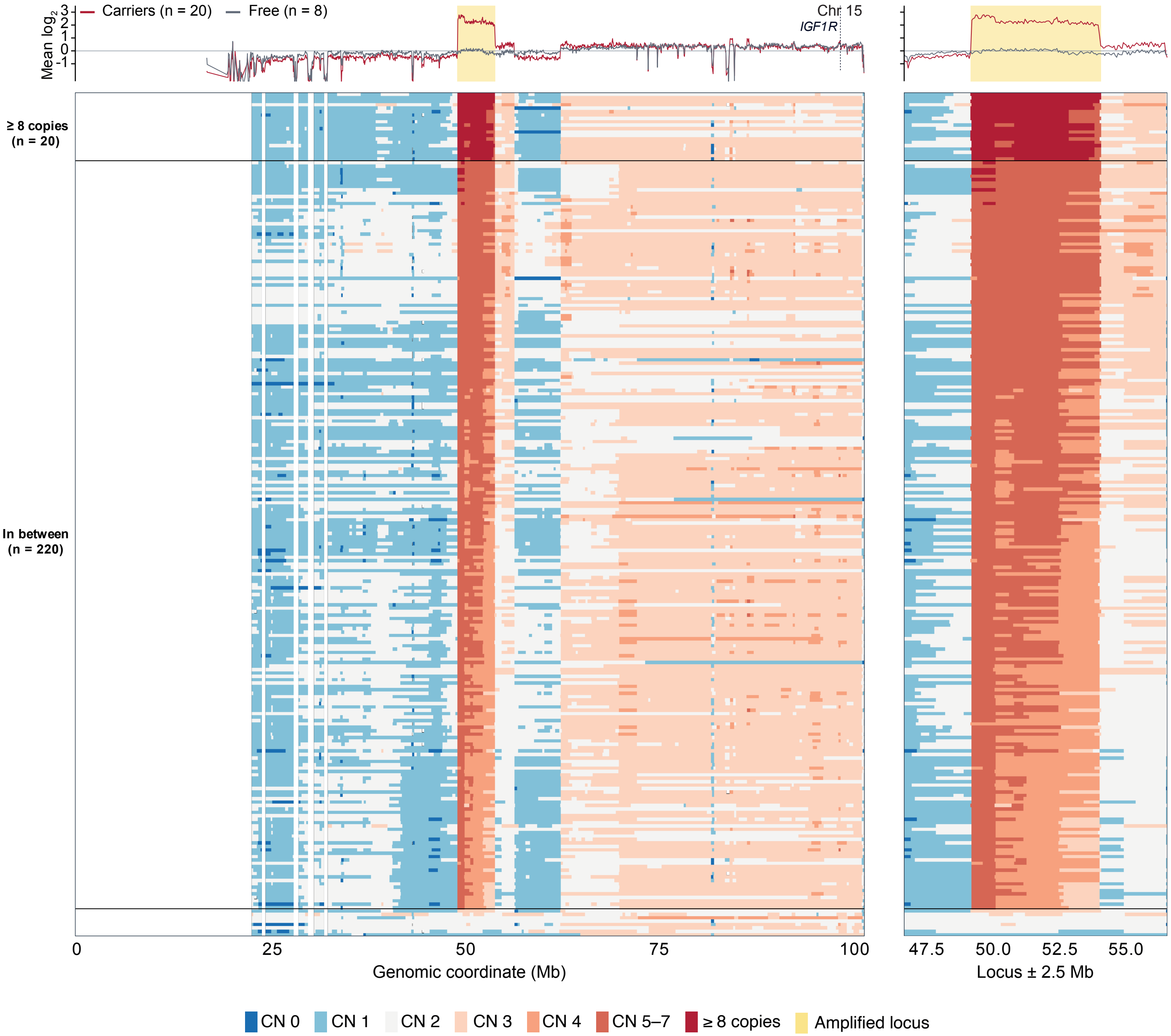

### Supplementary Figure Legends

#### Supplementary Figure 1. CNATrace extracts genome-wide copy number profiles from CUT&RUN and CUT&Tag data.

Genome-wide copy number profiles at 25 kb bin resolution (chr1–chr19, chrX; mm10) for six CUT&RUN and CUT&Tag samples, generated by CNATrace. Each panel shows bin-level log2 ratios (dots) overlaid with CBS-segmented copy number states (colour-coded horizontal lines). Top two panels: CUT&RUN H3K27me3 from KI-Oli-neu (Castelo-Branco lab, GSE163495) and from primary mouse OPCs (mOPC). The Oli-neu panel recovers the chr5 and chr15 amplifications seen in WGS (Figure 1E), whereas the mOPC panel shows a near-diploid profile as expected for a primary cell type. Bottom four panels: CUT&Tag H3K27ac replicates 1–4 from KI-Oli-neu (Castelo-Branco lab, GSE163495). All four replicates detect the chr5 and chr15 amplifications, though with higher bin-level noise than WGS or Hi-C, consistent with the sparser genome-wide coverage of antibody-guided cleavage assays. Bins are coloured by CBS-assigned integer copy number state (CN 0, dark blue; CN 1, light blue; CN 2, grey; CN 3–4, orange shades; CN 5–7, dark orange; ≥ 8, dark red).

#### Supplementary Figure 2. Hierarchical clustering of genome-wide copy number profiles groups samples by karyotype rather than assay type or laboratory.

Genome-wide copy number heatmap of all 47 DNA-based samples at 25 kb resolution (chr1–chr19, chrX; mm10). Each row is one sample; columns are 25 kb bins after filtering for bins with non-zero values in more than half the samples. CBS-segmented log2 ratios are clipped to [−3, 4] and displayed on a diverging colour scale (blue = loss, white = diploid, orange–red = gain). Row order is determined by Ward's hierarchical clustering on Euclidean distance; a dendrogram is shown on the left. Samples span eight assay types (WGS, Hi-C, ATAC-seq, ChIP-seq, CUT&RUN, CUT&Tag, RADICL-seq, GPSeq) from five laboratories. The clustering separates near-diploid samples (Casaccia lab ChIP-seq, HKUST-Oli-neu WGS, mESC) from amplified KI-Oli-neu samples, mirroring the PCA separation in Figure 1D. Within the amplified cluster, samples group primarily by karyotype similarity rather than assay type, with WGS, Hi-C, ATAC-seq, and GPSeq samples interleaved.

#### Supplementary Figure 3. Chr15 amplification is stable across four Oli-neu stocks and passages.

**(A)** Left: lineage tree showing the provenance of four Oli-neu stocks from J. Trotter's laboratory (Mainz). Right: chromosome 15 copy number profiles at 25 kb bin resolution from WGS for each stock. Red-shaded zones mark the two amplified regions (61–70 Mb and 85–104 Mb). All four stocks — Trotter P10, Trotter P23, HKUST-Oli-neu P41 and KI-Oli-neu working stock — carry comparable chr15 amplification, in contrast to the bidirectional chr5 drift observed in Figure 1F.

**(B)** Violin plots of bin-level log2 ratios within the chr15 amplified zones (61–70 Mb and 85–104 Mb) across the four stocks, with internal boxplots showing median and interquartile range (n = 1,012 bins per stock, i.e. the 25 kb bins spanning the two amplified zones). The median log2 ratio is similar across all stocks, confirming that the chr15 amplification is a stable chromosomal feature that does not decay with passage.

**Supplementary Figure 4. DNA-FISH validation in mESC confirms diploid copy number at the chr5 locus.**

**(A)** Comparison of WGS copy number and DNA-FISH dot counts for mESC (CD15) on chr5 (25–45 Mb), displayed in the same format as Figure 2A. The bottom panel shows the mESC WGS profile (25 kb bins, grey) with CBS segments (dark horizontal lines) at near-diploid levels across the region. Coloured circles show mean FISH dots per G1 nucleus for four probes (Probe 1, Probe 2, Probe 3, Probe 4), with error bars indicating the interquartile range. All probes yield approximately two dots per nucleus, consistent with the diploid WGS profile and confirming that the chr5 amplification is specific to the KI-Oli-neu lineage.

**(B)** Example mESC nuclei (GS092 imaging session) showing DAPI (Hoechst counterstain), individual probe channels (Probe 1, Probe 2, Probe 3, Probe 4) and a merged overlay. Each channel shows one to three dots per nucleus, consistent with diploid copy number. Dot counts per nucleus are annotated in each panel. Scale bars: 5 µm.

**Supplementary Figure 5. Copy number correction selectively removes dosage-driven GO terms while preserving neurodevelopmental biology.**

Scatter plot of GO/KEGG/Reactome enrichment significance for terms from the original upregulated gene list (x-axis, −log10 FDR p-value) versus the CN-corrected gene list (y-axis). The corrected list was obtained by removing genes that lost differential expression status after regression-based copy number correction from the upregulated set (CAGE, Oli-neu vs mESC). Terms on the diagonal (grey dashed line) are unaffected by correction. Green points denote retained terms; red points denote terms that fell below significance after removing CN-vulnerable genes; orange points denote attenuated terms. Key lost terms include "oligodendrocyte differentiation", "voltage-gated channel activity" and "kinase activity", consistent with the removal of dosage-confounded genes such as *Kcnq3*. Retained terms — neurogenesis, nervous system development, synaptic signaling, cell differentiation — represent genuine OPC/oligodendrocyte transcriptional identity that is robust to CN correction.

#### Supplementary Figures 6–9. Copy number stock heatmaps for ten widely used human cell lines.

Genome-wide copy number heatmaps for the ten human cell lines with the most samples and identifiable CN stocks in the CNATrace atlas, presented one cell line per page. Each page shows all clean samples assigned to stocks, with rows ordered by stock and columns spanning chromosomes 1–22 and X (hg38). Colour encodes integer copy number state (CN 0, dark blue, to ≥ 8 copies, dark red); CN 2 (diploid) is white. A colour tab on the left indicates the source database (ENCODE, 4DN, GEO). Below each heatmap, a comparison track highlights in yellow the regions where stock consensuses differ (≥ 10 Mb), and consensus CN tracks show the modal CN state per stock. A record-name strip on the left annotates the catalogue identifiers (CCL, CRL, etc.) for samples where this information is available.

**(6A)** HeLa: 88 clean samples in 3 stocks (44 unassigned), consensuses differ in 39 regions ≥ 10 Mb (1,032 Mb).

**(6B)** HepG2: 88 clean samples in 2 stocks (9 unassigned), consensuses differ in 24 regions ≥ 10 Mb (802 Mb). **(6C)** MDA-MB-231: 42 clean samples in 3 stocks (37 unassigned), consensuses differ in 31 regions ≥ 10 Mb (536 Mb).

**(7A)** A549: 65 clean samples in 4 stocks (41 unassigned), consensuses differ in 25 regions ≥ 10 Mb (484 Mb). **(7B)** MCF-7: 197 clean samples in 3 stocks (51 unassigned), consensuses differ in 19 regions ≥ 10 Mb (390 Mb).

**(7C)** U2OS: 58 clean samples in 2 stocks (41 unassigned), consensuses differ in 7 regions ≥ 10 Mb (112 Mb).

**(8A)** LNCaP: 72 clean samples in 2 stocks (8 unassigned), consensuses differ in 3 regions ≥ 10 Mb (74 Mb).

**(8B)** K562: 266 clean samples in 1 stock (23 unassigned).

**(9A)** HCT116: 207 clean samples in 1 stock (5 unassigned).

**(9B)** HeLa-S3: 97 clean samples in 1 stock (29 unassigned).

#### Supplementary Figures 10–12. Recurrent focal amplifications at oncogene loci across human cell lines.

One page per recurrent focal amplification locus, grouped by cell line. Each page shows the whole-chromosome mean log2 ratio for carrier samples (red) and amplification-free samples (grey), with a yellow-shaded window marking the amplified locus. A zoomed inset shows the locus ± 2.5 Mb. Below, a per-sample CN heatmap displays all clean samples grouped into three tiers: ≥ 8 copies (carrier), intermediate and < 4 copies (free). Colour encodes integer copy number state as in Supplementary Figures 6–9. Where known oncogenes lie within or near the amplified locus, their positions are marked with dashed vertical lines and labelled.

**(10A–D)** SH-SY5Y, SW 480, HuH-7, THP-1.

**(11A–B)** K562, VCaP.

**(12A–B)** HL-60, MCF-7.
